# EEG Microstate Development in Early Childhood Tracks the Spatial Reorganization of a Maturing Brain Rhythm

**DOI:** 10.64898/2026.12.18.775182

**Authors:** Armen Bagdasarov, Michael S. Gaffrey

**Author notes:** Address: Center for Child Development, Children’s Wisconsin, 1250 N. 113th St., Ste 200, Wauwatosa, WI 53226, United States.

## Abstract

EEG microstates, brief periods of quasi-stable scalp topography, are increasingly used to study brain development, but whether their development reflects maturing brain states or the maturing EEG spectrum is unknown. We examined microstates in 1,875 children from the YOUth Cohort Study, recorded during social and nonsocial passive viewing at three visits (mean ages 5.4 months, 10.3 months and 3.6 years). Five maps appeared at every age in full-sample templates, and four replicated across independent halves of the sample at every age. Split-half replication at matched sample sizes also identified an infant-specific map at 5 months and a seventh map at 3 years. The Infant map declined after 10 months, three maps increased toward 3 years, all maps shortened with age, and social viewing reduced the Infant map, especially in infancy. These effects were robust and occurred within children. Meanwhile, the dominant rhythm accelerated from 6.1 to 8.7 Hz. Surrogate data preserving only each recording’s multichannel cross-spectrum reproduced the microstate measures and almost all their development, and in simulations, the test detected discrete switching of about 7.5% of the signal in the median setting. Maps also clustered over seconds beyond the stationary spectrum. A stable child-level microstate profile was missed by conventional spectral measures but reproduced by surrogates. These findings provide new evidence that microstate development in early childhood may largely reflect the spatial reorganization of maturing oscillatory activity. Microstate findings should therefore be interpreted alongside spectral development in future work. These results warrant replication in other cohorts and tasks.

## 1. Introduction

The first years of life are a period of rapid reorganization in large-scale brain function (Gao et al., 2015; Gilmore et al., 2018; Grayson & Fair, 2017; Johnson, 2001). Electroencephalography (EEG) is well suited to studying this reorganization because it is noninvasive, relatively tolerant of movement and short recordings, and can be reliably acquired during passive video viewing from early infancy (Bell & Cuevas, 2012; Buzzell et al., 2023; Noreika et al., 2020). Microstates are brief periods, typically tens of milliseconds (ms) to just over 100 ms, during which the scalp topography remains quasi-stable before changing to another configuration (Lehmann et al., 1987; Michel & Bréchet, 2026; Michel & Koenig, 2018). A small number of template maps typically describes the data, and the temporal properties of each map (coverage, duration and occurrence) are used as indices of large-scale network dynamics (Custo et al., 2017; Khanna et al., 2015; Michel & Bréchet, 2026; Michel & Koenig, 2018). Microstate analysis is increasingly applied in infants and young children, where these properties are examined as potential markers of typical and atypical development (Adibpour et al., 2025; Bagdasarov, Brunet, et al., 2024; Bagdasarov et al., 2022, 2025; Bagdasarov, Roberts, et al., 2024; Ghosh et al., 2025; Hermans et al., 2023; Hill et al., 2023; Kelsey et al., 2026; Khazaei et al., 2021; McDevitt & Gartstein, 2025).

Interpreting developmental change in microstates, however, is complicated by two issues that are especially relevant in early childhood. First, it is unclear whether the set of maps itself changes with age. Infant and child studies recover topographies that resemble canonical adult maps (Bagdasarov, Brunet, et al., 2024; Bagdasarov et al., 2025; Ghosh et al., 2025; Hill et al., 2023; Kelsey et al., 2026), but they differ in how many maps they report, and some describe maps with no clear adult counterpart (Kelsey et al., 2026). Recent longitudinal studies, for example, identified five to six maps in the first year and additional maps from the second year or after infancy (Ghosh et al., 2025; Kelsey et al., 2026). Such differences could reflect developmental change or method, because the maps recovered depend on how k is chosen, on sample size and data quality, and on how maps are distributed in topographic space. Few studies have followed the same children longitudinally with identical recording and processing procedures, and fewer still have compared ages at matched sample sizes.

Second, the EEG power spectrum reorganizes more rapidly in the first years of life than at any later time: the dominant rhythm accelerates from roughly 6 Hz in early infancy toward the alpha range by the preschool years, and, beyond this peak, power shifts from slow activity below 4 Hz toward faster frequencies across the spectrum (Elhamiasl et al., 2024; Marshall et al., 2002; Ünsal et al., 2024; Wilkinson et al., 2024). Because both the topographies of microstates and their temporal properties (how long each map lasts and how often it occurs) are closely tied to oscillatory activity (Férat, Seeber, et al., 2022; Hill et al., 2023; Milz et al., 2017; von Wegner et al., 2017; Zanesco & Perez, 2026), age-related changes in microstate measures may reflect the maturing spectrum. For example, microstate durations shorten across infancy and childhood (Ghosh et al., 2025; Kelsey et al., 2026), which could be equally interpreted as faster transitions between network states or a faster dominant rhythm.

Resolving these issues requires a clearer account of what microstates represent. Microstates are usually interpreted as discrete, quasi-stable states of distributed networks, with duration indexing the stability of a state (Britz et al., 2010; Michel & Koenig, 2018; Tarailis et al., 2024).

Segmentation, however, imposes discreteness: clustering returns the requested number of maps whether or not distinct states exist, and topographies vary continuously between template maps (Haydock et al., 2025; Mishra et al., 2020; Rošťáková & Rosipal, 2026; Shaw et al., 2019; Van De Ville et al., 2010). An alternative account comes from coordination dynamics, in which brain activity reflects continuously evolving, metastable coordination among oscillating regions rather than switching among discrete states (Bagdasarov & Gaffrey, Under Review; Kelso, 2012; Tognoli & Kelso, 2014). In this view, microstates describe the dominant spatial patterns through which oscillatory activity is coordinated across the scalp. The two accounts can be distinguished with spectrum-preserving surrogates (Prichard & Theiler, 1994; Theiler et al., 1992), which retain a recording’s multichannel cross-spectrum (how much power each frequency carries at each electrode and how strongly electrodes covary at each frequency) while destroying all other temporal structure. Unlike the label-sequence surrogates used to test microstate syntax (von Wegner et al., 2017, 2025), they test whether the sequence itself follows from the signal’s spectrum. In adult resting-state EEG, microstate measures obtained from such surrogates, and from linear autoregressive models of the data, closely matched those of the real recordings (Jajcay & Hlinka, 2023), but this test has not been applied to development. If microstates reflect discrete states with dynamics of their own, surrogates should fail to reproduce them; if they reflect the spatial organization of oscillatory activity, surrogates should reproduce them.

However, whether such a test would detect discrete states if they were present has not been established. As a result, it remains unknown whether developmental changes in microstates reflect maturing network states, the reorganization of oscillatory coordination, or some combination thereof.

Using data from the YOUth Cohort Study (Onland-Moret et al., 2020), the current study tested whether developmental changes in microstate properties require additional temporal organization beyond that captured by the multichannel cross-spectrum. Simulations further assessed the sensitivity of this approach to specified forms of discrete-state switching. We first asked which maps are present at each age and how their coverage, duration and occurrence change with age, viewing condition, and sex. We then estimated how much of these changes is explained by spectral measures and whether spectrum-preserving surrogates reproduce them. Finally, we examined whether microstates capture anything beyond the spectrum, both in how the dominant maps fluctuate over several seconds and in a stable profile that distinguishes individual children.

## 2. Methods

### 2.1. Participants

Data were obtained from the Baby and Child cohort of the YOUth Cohort Study, a population- based longitudinal study of child development in Utrecht, the Netherlands. The design, recruitment and inclusion and exclusion criteria of the cohort are described in Onland-Moret et al. (2020). The present analyses used EEG recorded at visits at approximately 5 months (5m; 4 to <7 months), 10 months (10m; 9 to <12 months) and 3 years (3y; 24 to <60 months) of age (mean ± SD: 5.4 ± 0.8, 10.3 ± 0.8 and 43.5 ± 9.7 months). The analyzed sample comprised 1,875 children (922 girls; sex assigned at birth) and 3,183 visits (Section 3.1). Families were predominantly of high socioeconomic status (Supplementary Results R1). The YOUth Cohort Study was approved by the Medical Research Ethics Committee Utrecht, and data for the present analyses were obtained under a data use agreement. The study was pre-registered on the YOUth Registry of the Open Science Framework (https://osf.io/8z92n/). The present analyses were approved by the Institutional Review Board of the Medical College of Wisconsin.

### 2.2. EEG acquisition

Children sat on a caregiver’s lap or in a highchair facing a monitor. Children watched alternating 60-second (s) sets of nonsocial videos (moving toys; Jones et al., 2015) and social videos (women singing nursery rhymes), each shown three times with a randomized starting condition (up to 180 s per condition). EEG was recorded at 2,048 Hz from 32 electrodes placed according to the international 10-20 system (ActiveTwo, BioSemi). Equipment and stimuli were identical at all visits (Onland-Moret et al., 2020; Supplementary Methods S1).

### 2.3. EEG preprocessing

Preprocessing (Supplementary Methods S2) was performed in MATLAB with EEGLAB (Delorme & Makeig, 2004). Data were downsampled to 256 Hz and band-pass filtered at 1-20 Hz, bad channels were interpolated, and data were re-referenced to the average. Extended Infomax independent component analysis (ICA; Lee et al., 1999) was trained on a copy of the data cleaned with artifact subspace reconstruction (i.e., bad data removed, not reconstructed; Chang et al., 2020; Mullen et al., 2015), and artifactual components, identified with iMARA (Marriott Haresign et al., 2021), were removed from the uncleaned data. Data were segmented by condition into 1-s epochs, and epochs with ocular or widespread artifact were flagged. Each condition was trimmed to its first 120 unflagged epochs (120 s; Bagdasarov, Brunet, et al., 2024), and epochs were joined only where the recording was continuous. Recordings with more than five bad channels, fewer than 120 unflagged epochs per condition, or outlying values on at least two of six metrics of topographic quality were excluded.

### 2.4. Microstate analysis

Microstate analyses used Pycrostates (Férat, Scheltienne, et al., 2022) and MNE-Python (Gramfort et al., 2013), and all analytic parameters are reported in Supplementary Methods S5, generated with the Microstate Analysis Reporting System (MARS; Bagdasarov, Under Review). After spatial filtering (Michel & Brunet, 2019), the peaks of global field power (GFP) of each recording were clustered with polarity-invariant modified k-means (Pascual-Marqui et al., 1995) for k = 4-7, and the resulting individual maps were pooled across both conditions into group templates. The primary template was age-balanced, combining 50 draws of 820 sessions per age into a consensus.

Rather than choosing the number of maps with fit criteria, we defined a map as present at an age if it replicated across independent halves of 820 children of that age (25 random splits). A value of k was considered replicable if, in at least 90% of splits, every map in one half matched one in the other at |r| ≥ 0.80, and a map was considered present if it was recovered in at least 90% of half-sample templates at a replicable k.

To track maps across development with a single set of maps, we assembled a template comprising every map identified at any age: S1-S5 from the age-balanced template at k = 5, the Infant map from the 5m and 10m templates at k = 6, and M7 from the 3y template at k = 6. Maps were compared with published maps (Custo et al., 2017) by spatial correlation (Supplementary Methods S3).

After normalization by each recording’s median GFP, every sample of each continuous run was assigned to its best-correlated template map (|r| ≥ 0.50; otherwise unlabeled), with temporal smoothing (Pascual-Marqui et al., 1995) and a minimum segment duration of 27.3 ms. For each map, we computed coverage (proportion of labeled time), mean duration, and occurrence (segments per second). As a robustness check, all recordings were also backfit with the five shared maps alone (Supplementary Methods S4).

### 2.5. Statistical models

Each map and measure was modeled separately (21 models) with Bayesian multilevel models in brms with Stan (Bürkner, 2017). Coverage was transformed to centered log-ratios across maps, and duration and occurrence were log-transformed. Fixed effects were condition × sex × age, with age modeled as a natural cubic spline of log age, and random effects were included for children and child-visits (Supplementary Methods S6). We report posterior medians with 95% credible intervals (CrI) for condition and sex effects at each visit and for change from 5m to 10m and from 10m to 3y, in percentage points (pp) of coverage or as percentage change.

Effects were re-estimated with five recording-quality covariates and with the five-map template. Practical significance was evaluated against regions of practical equivalence (ROPE; Kruschke, 2018) set in advance (±0.5 pp for coverage; ±2% for duration and occurrence). Attrition was evaluated by comparing returning and non-returning children on their earlier measures, and within-child change was estimated both in children with all three visits and with a Mundlak (1978) specification separating within-child from between-child age effects (Supplementary Methods S7).

### 2.6. Spectral analysis

Multitaper spectra (Babadi & Brown, 2014; Thomson, 1982; 2-s windows, 2-18 Hz) were computed from the same epochs. The primary measure was relative band power (slow, 2-4 Hz; theta, 4-6 Hz; low alpha, 6-9 Hz; high alpha, 9-12 Hz; beta, 12-18 Hz). The individual peak frequency and peak height of the dominant rhythm (4-12 Hz) were analyzed for recordings with a clear peak. To estimate how much of each microstate effect accompanies spectral development, five whole-scalp spectral measures were added to each model as covariates (attenuation) and, after standardization within visit, entered as between-child and within-child predictors (coupling) (Supplementary Methods S8-S9).

### 2.7. Spectrum-preserving surrogates and simulations

Each continuous run was phase-randomized in a multivariate way (Prichard & Theiler, 1994): every frequency component received the same random phase shift on all channels, which preserves each recording’s power spectra and cross-spectra exactly while destroying all other temporal structure. One surrogate per recording was passed through the identical microstate pipeline. Real and surrogate data were compared on levels, individual differences, age and condition effects, within-child change, and duration distributions.

To determine whether this test would detect discrete states, we simulated 4,680 recordings. Each was built on a real recording and combined its phase-randomized background with a semi- Markov sequence of the seven maps carrying the recording’s own rhythm, with switching contributing from 0% to 100% of signal variance. Successive maps were drawn without transition preferences. The primary measure was how much better data fit the maps than their own surrogates, in global explained variance (GEV) and mean |r| (Supplementary Methods S10- S11).

### 2.8. Seconds-scale clustering and child-level analysis

To test for reorganization over seconds, each map’s coverage was computed in 1-, 2- and 4-s windows within continuous runs, and the variance of windowed coverage was compared between real and surrogate data, before and after removing variance predicted by band power. Its stability across conditions and visits was assessed with Spearman correlations.

To assess individual children, ridge regression (Friedman et al., 2010; Hoerl & Kennard, 1970) predicted log age from microstate features (coverage and duration of the seven maps), spectral features, or both, with folds grouped by child. Each child’s bias-corrected brain-age gap was residualized on the spectral gap and on whole-scalp and regional spectral measures, and its stability across visits was estimated (Supplementary Methods S12-S13). The remaining component was further residualized on age predicted from power along the leading eigenvectors of the cross-spectrum (eigenmodes), and separately on the gap obtained by applying the microstate model to each recording’s spectrum-preserving surrogate (Supplementary Methods S16). Further analyses summarized in the Results are described in Supplementary Methods S14- S15.

## 3. Results

### 3.1. Sample

Of 4,320 preprocessed recordings, 3,183 child-visits (74%) were retained (Supplementary Fig. S1): 1,293 at 5m, 1,070 at 10m and 820 at 3y, from 1,875 children. Each session contributed a social and a nonsocial recording (6,366 in total). Of the 1,875 children, 265 contributed all three visits, 778 contributed two and 832 contributed one.

### 3.2. Microstate maps across early childhood

Five maps appear in the templates at every age (**Fig. 1a**; Supplementary Table S1). At 5 and 10 months, the k = 5 templates matched map for map (all |r| ≥ 0.98). At 3 years, S1-S3 and S5 replicated at k = 7 (96-98% of half-samples), whereas S4, although present in the full template and covering about 8% of labeled time, was recovered in at most 66% of half-samples.

**Fig. 1.**
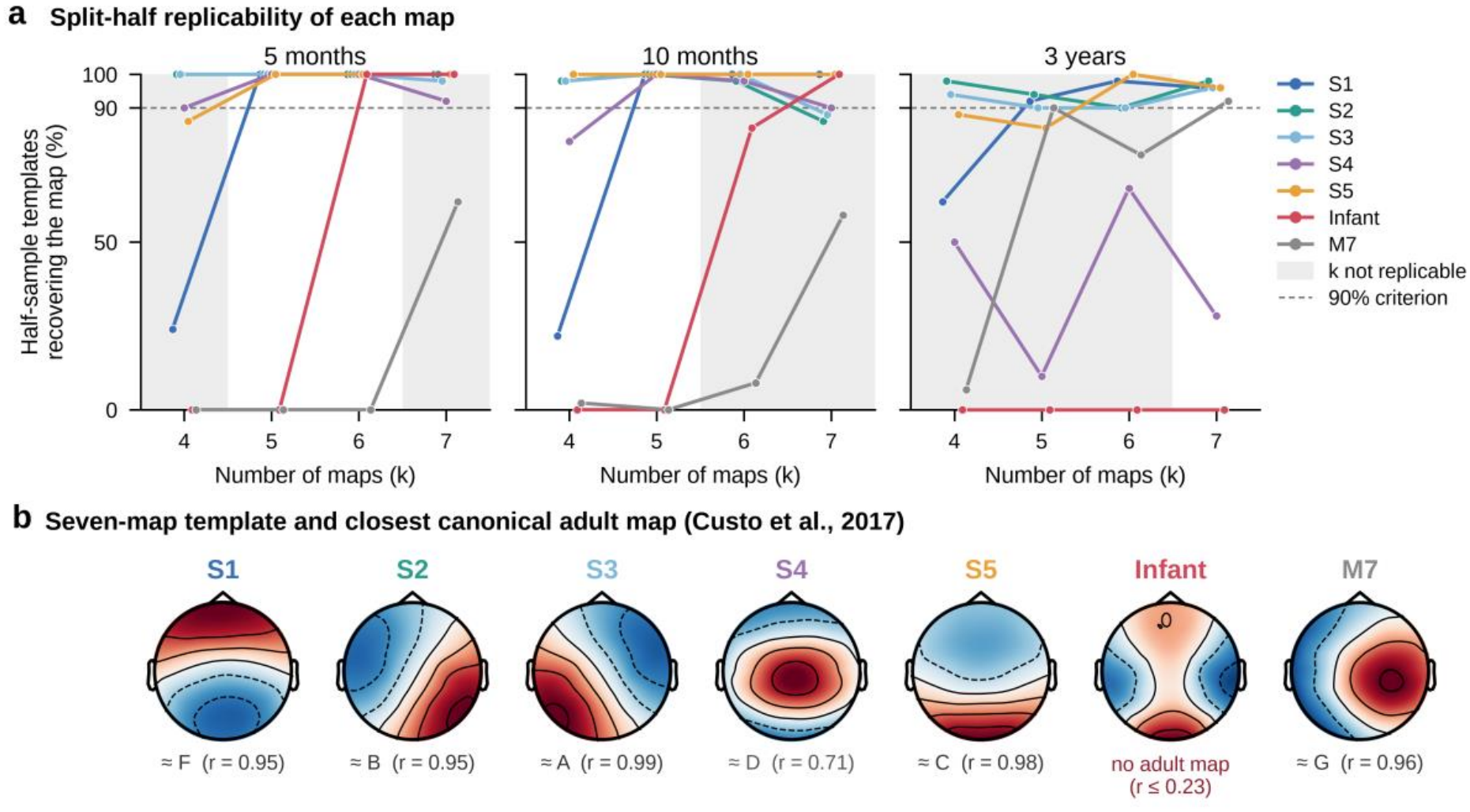
Microstate maps across early childhood. (a) Percentage of half-sample templates recovering each map at k = 4-7. Grey bands, k not replicable; dashed line, 90% criterion. Points are offset horizontally for visibility. (b) The seven-map template with the closest canonical adult map and its spatial correlation. Map polarity is arbitrary.

Additional maps depend on age. At 5m, k = 5 and 6 replicated, and the sixth map was an “Infant” map in every half-sample. At 10m, only k = 4 and 5 replicated (k = 6, 68% of splits; k = 7, 64%), although the Infant map was recovered in every half-sample at k = 7. At 3y, k = 7 replicated (96% of splits), with M7 recovered in 92% of half-samples and the Infant map in none. The Infant map was therefore present at 5m and M7 at 3y.

The seven maps are shown in **Fig. 1b**. Five corresponded closely to canonical adult maps (Custo et al., 2017; r = 0.95-0.99), S4 only moderately (r = 0.71 with map D), and the Infant map to none (r ≤ 0.23; Supplementary Results R2). S3, S2, S5, S1 and M7 corresponded to canonical maps A, B, C, F and G.

### 3.3. Template fit

The seven-map template fit all ages equally well: GEV was 0.63-0.64 and 7-8% of samples were unlabeled at every visit. S1 and S5 each covered approximately 25% of labeled time, S2 and S3 13-16% each, S4 8%, the Infant map 8% at 5m and 10m and 5% at 3y, and M7 6-7%. Unlabeled samples occurred at low-GFP moments (Supplementary Results R3).

### 3.4. Development, viewing condition and sex

Effects for all maps and measures are shown in Supplementary Fig. S2, and most effects on coverage were below 1 pp.

The Infant map declines after 10 months (**Fig. 2**). Infant-map coverage decreased slightly from 5m to 10m (-0.6 pp; 95% CrI, -0.7 to -0.5) and markedly from 10m to 3y (-2.6 pp; -2.7 to -2.5). Its occurrence changed little to 10m (+0.8%) and then declined by 24%.

**Fig. 2.**
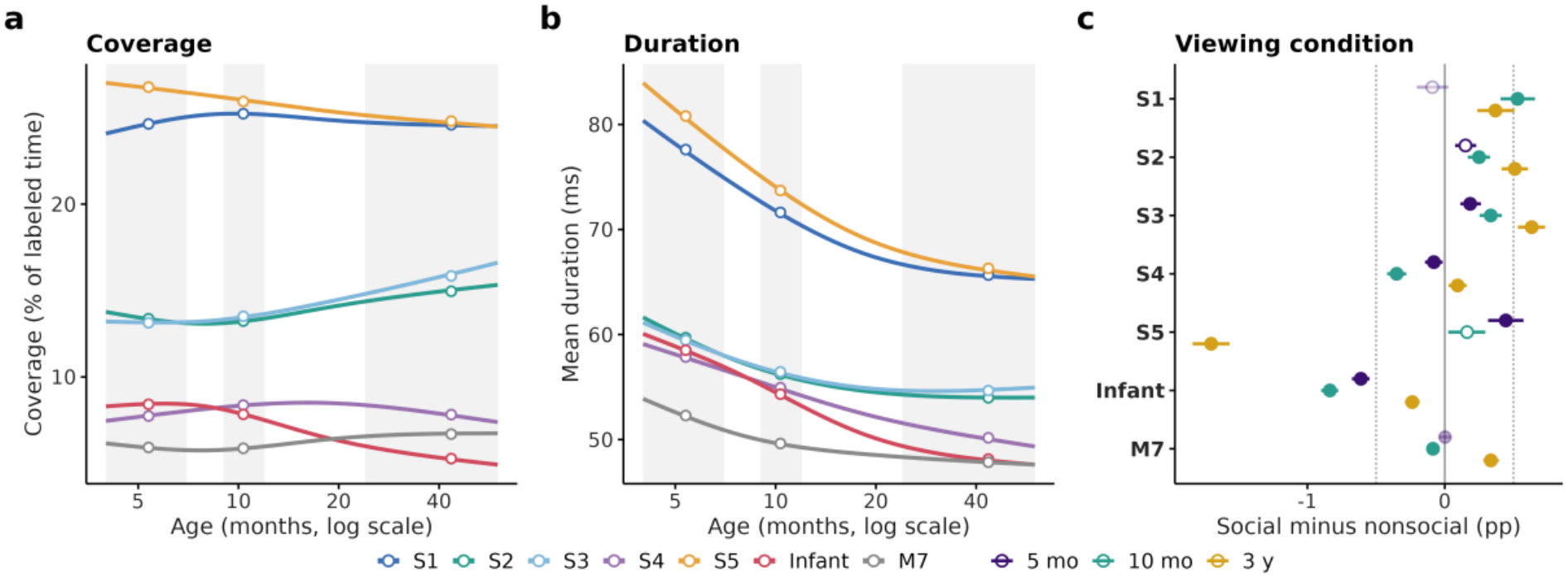
Development and viewing condition. (a) Coverage and (b) mean duration across age: model curves (posterior medians, averaged over condition and sex) and observed visit means (open circles). Grey bands, visit age windows. (c) Social minus nonsocial coverage at each visit (posterior median, 95% CrI). Faded, CrI includes zero; open, not robust to quality covariates or the five-map template; dotted lines, region of practical equivalence.

S2, S3 and M7 increase toward 3 years. From 10m to 3y, coverage increased for S2 (+1.8 pp), S3 (+2.5 pp) and M7 (+0.9 pp), driven by more frequent occurrence (S2, +19%; S3, +23%; M7, +20%).

All maps become shorter. Mean duration decreased with age for every map, by 5-8% from 5m to 10m. From 10m to 3y, S1, S4, S5 and the Infant map continued to shorten markedly (-8% to - 11%), whereas S2, S3 and M7 shortened less (-3% to -4%).

Social viewing reduces Infant-map time and, at 3 years, S5. The Infant map was less prevalent during social than nonsocial viewing at every visit (-0.6, -0.8 and -0.2 pp at 5m, 10m and 3y), with shorter and less frequent segments. At 3y, social viewing reduced S5 coverage by 1.7 pp and S5 duration by 5.4%, the largest condition effect observed. Social viewing increased S2 and S3 coverage, most strongly at 3y (+0.5 and +0.6 pp). At 10m, social viewing also increased S1 coverage (+0.5 pp), an effect that survived both refits.

Sex differences are small. In infancy, boys had longer durations than girls for most maps (+1.2% to +3.7%), but only S4 (5m and 10m) and S5 (5m) durations exceeded the ROPE, along with higher S4 occurrence at 10m (+5.6%). At 3y, sex differences were small; only lower Infant-map occurrence in boys (-5.1%) exceeded the ROPE.

### 3.5. Robustness

The core findings are robust (Supplementary Table S2). Estimates adjusted for recording quality and those from the five-map template correlated with the primary estimates at r = 0.993 and 0.994, and the main developmental and condition effects survived both refits and exceeded the ROPE. Differences between returning and non-returning children were small (|d| ≤ 0.19) and ran in directions that would attenuate rather than produce the age effects, and the main age-related changes were as large or larger within children.

Of 219 effects whose 95% CrI excluded zero, 140 were negligible or uncertain relative to the ROPE, including most interactions and most infant condition effects on S2-S5. The 5m to 10m increase in S1 coverage and the 10m to 3y increase in S4 occurrence did not survive adjustment for recording quality and are not interpreted (Supplementary Results R4).

### 3.6. The developing spectrum

A single dominant rhythm accelerates and strengthens (**Fig. 3**). The dominant peak shifted from 6.1 Hz at 5m (within the adult theta range) to 7.1 Hz at 10m and 8.7 Hz at 3y (within the adult alpha range), peak height rose from 0.07 to 0.29 log10 units above the surrounding spectrum, and the proportion of recordings with a clear peak increased from 54-59% to 91-93%.

**Fig. 3.**
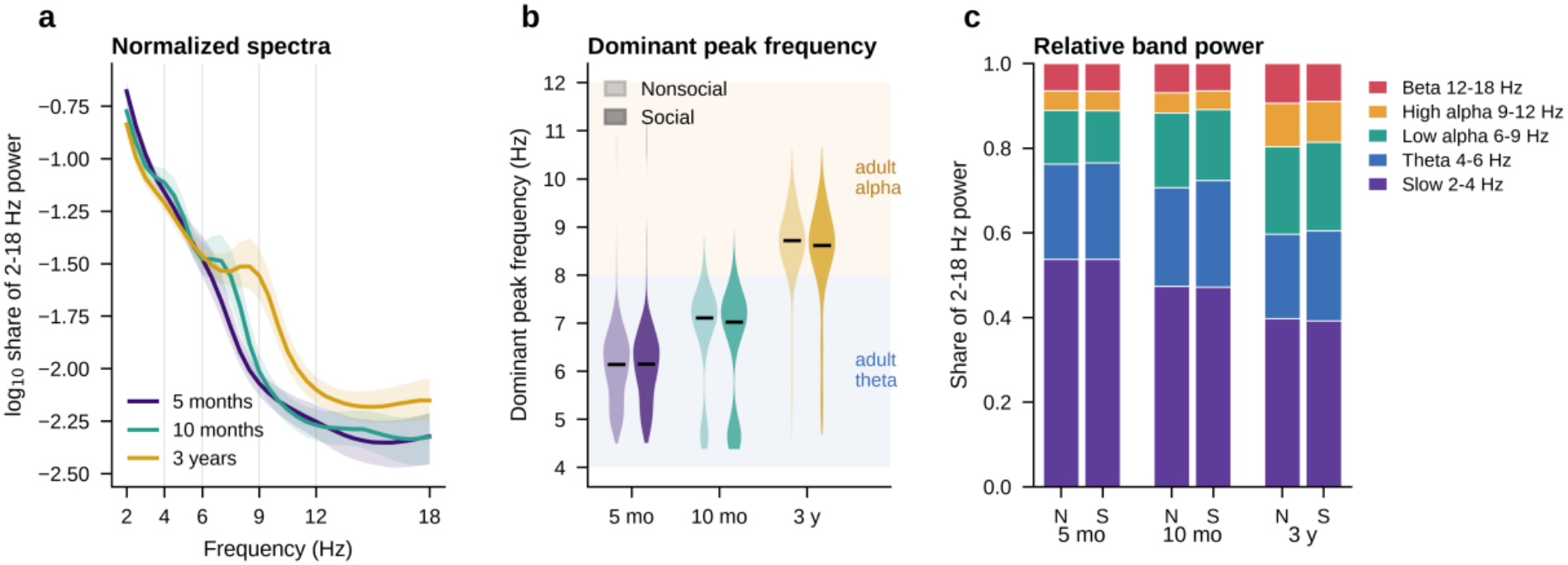
The developing EEG spectrum. (a) Normalized power spectra (median, interquartile range). (b) Dominant peak frequency in recordings with a clear peak (light, nonsocial; dark, social; black lines, medians); shading marks the adult theta and alpha ranges (4-8 and 8-12 Hz). (c) Median relative band power (N, nonsocial; S, social).

Power shifts from slow to faster frequencies. The slow-band proportion fell from 0.53 to 0.38- 0.39, low-alpha power rose from 0.12 to 0.20, high-alpha power approximately doubled, and beta power rose by about 40%. Within children, social viewing carried slightly more theta than nonsocial viewing at 10m and 3y, but hardly at 5m. Relative theta power was higher by a median of 1.6 and 1.4 percentage points at 10m and 3y (in 82% and 90% of children; Holm-corrected p < .001), compared with 0.2 points at 5m (55%).

### 3.7. Spectral contributions to microstate development

The spectrum accounted for the shortening of microstates but not for changes in map composition (**Table 1**; Supplementary Fig. S3).

**Table 1.** Proportion of each microstate effect explained by the spectrum.

| **Effect (primary model)** | **Explained by the spectrum** |
|---|---|
| Duration decrease, 5m → 10m (all seven maps) | 60-82% |
| Duration decrease, 10m → 3y | S2, S3 and M7, fully; S1, 93%; S5, 66%; S4, 50%; Infant, 46% |
| S2 and S3 increase, 10m → 3y | Coverage, 21-25%; occurrence, 43-50% |
| S5 decrease, 10m → 3y (coverage) | 14% |
| Infant-map decrease, 10m → 3y | Coverage, 7%; occurrence, none |
| Condition effects | None (median, 0%) |
| Sex effects | Median, 45%; 17 of 39 no longer credible |

With the spectrum held constant, several later decreases in duration disappeared or reversed, whereas changes in map composition and condition effects largely persisted. Maps did not occur in distinct spectral states: power around each map differed from that around GFP-matched moments of the other maps by less than 3% in every band.

### 3.8. Spectrum-preserving surrogates

Surrogates reproduce the microstate measures (**Fig. 4a-d**). Surrogate-to-real ratios were 0.99-1.02 for every map, measure and visit, and each recording’s surrogate predicted its coverage (p = 0.82-0.97), occurrence (0.78-0.93) and duration (0.54-0.91).

**Fig. 4.**
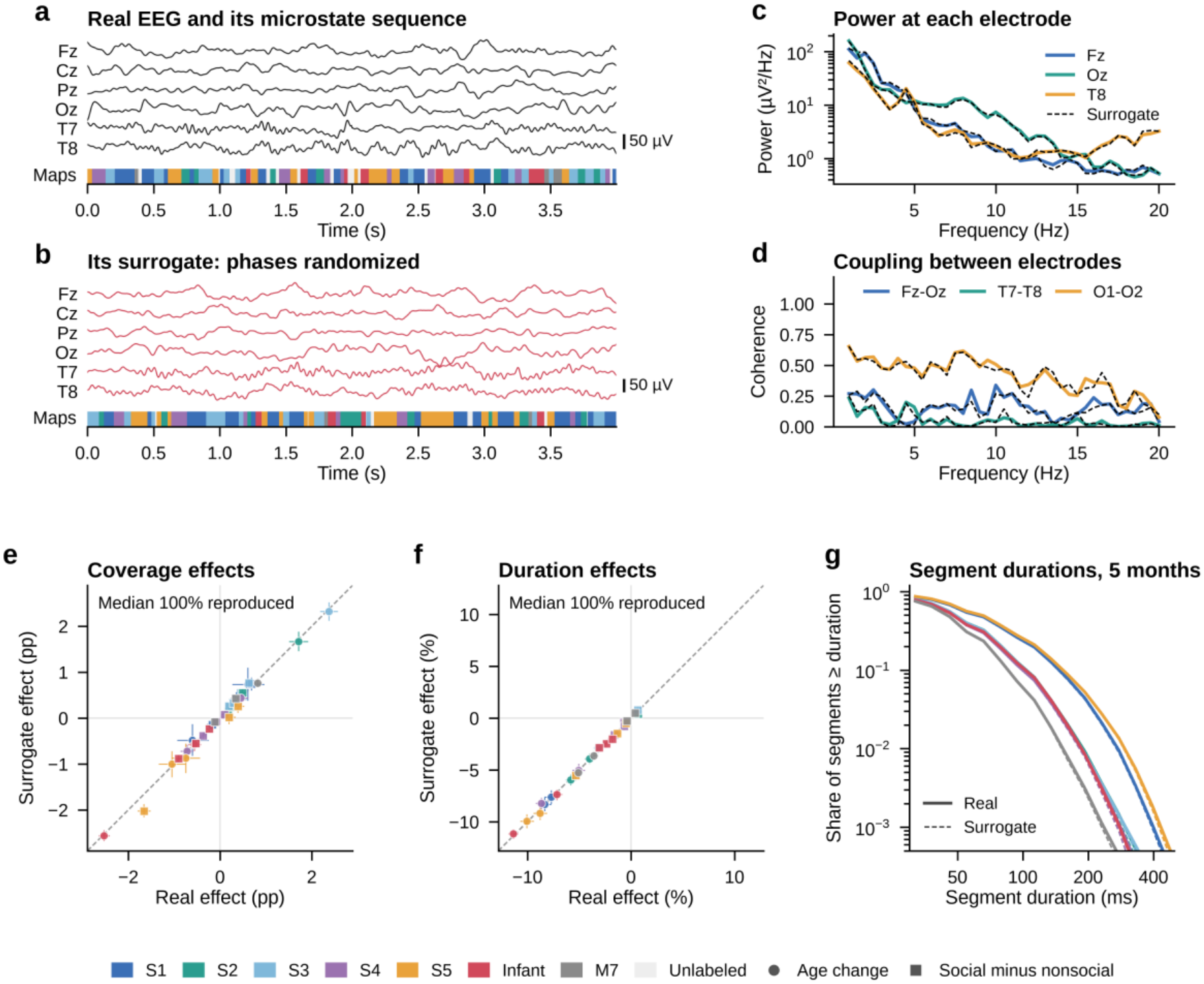
Spectrum-preserving surrogates. (a-d) One 10-month recording: (a) real EEG and its microstate sequence, (b) its surrogate over the same 4 s, (c) power spectra and (d) coherence for real (colored) and surrogate (dashed) data. (e, f) Credible age (circles) and condition (squares) effects on (e) coverage and (f) duration in real vs surrogate data (95% CIs); dashed line, identity. Inset text, median percentage of each real effect reproduced in surrogate data (age and condition effects pooled). (g) Segment-duration distributions at 5 months, real (solid) vs surrogate (dashed).

Surrogates reproduce developmental and condition effects. Surrogates reproduced a median of 100% of age effects (**Fig. 4e, f**), including the decline of the Infant map from 10m to 3y (visit means, -2.5 pp real vs -2.6 pp surrogate) and every decrease in duration (91-104%), and a median of 103% of condition effects. Within children, real and surrogate changes between visits agreed closely (median ratios, 0.99-1.02). The remaining real-surrogate differences were small (mostly 0.1-0.4 pp; Supplementary Results R7).

Surrogates reproduce segment durations (**Fig. 4g**). Median segment durations were identical to within one sample, the 99th percentile was at most 3% shorter in surrogates, and neither real nor surrogate data showed heavy-tailed dwell times.

### 3.9. Sensitivity to discrete states

The test is specific and sensitive (**Fig. 5**). Without switching, data and surrogates agreed in all 18 settings. With switching, simulated data fit the maps increasingly better than their surrogates, and switching was detectable from 7.5% of variance in the median setting and from at most 15% in every setting (gradual transitions were hardest to detect).

**Fig. 5.**
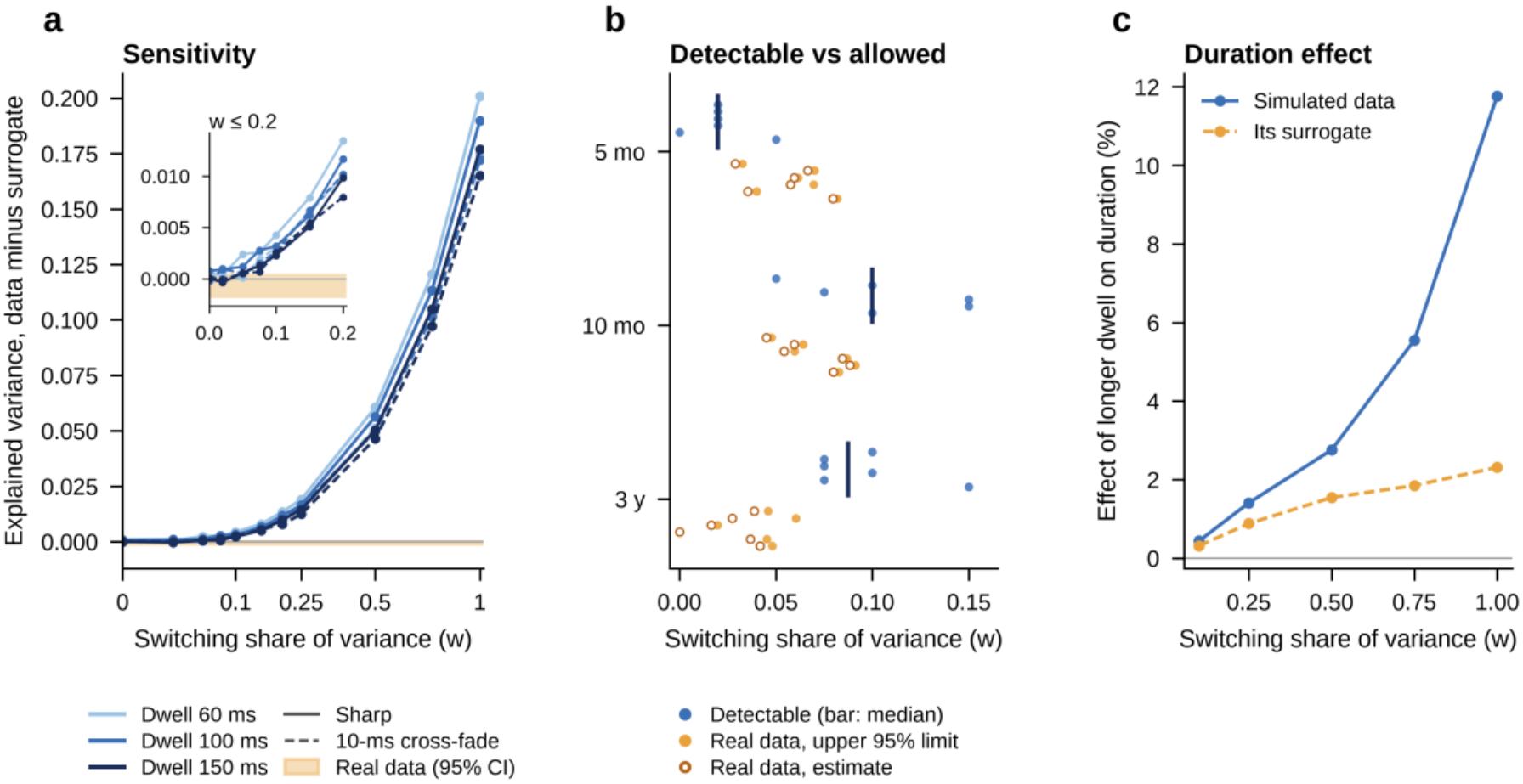
Sensitivity of the surrogate test to discrete states. (a) Data-minus-surrogate explained variance against the simulated switching share, by dwell time and transition type; inset, w ≤ 0.2; orange band, real data (95% CI). (b) Detectable switching share per simulation setting (blue; bar, median) and the share allowed by the real data (orange; filled, upper 95% limit; open, estimate). (c) Duration effect of discrete states in simulated data and their surrogates.

Real data show no signature of switching. Real-minus-surrogate differences (all within ±0.002) placed the real data at 0-9% switching, with an upper 95% limit of at most 9.1% in any setting, and real durations matched those of simulations without switching.

Duration effects are more diagnostic of discrete states than coverage effects. Surrogates reproduced 67-82% of occupancy effects generated by discrete states but only 20-63% of their dwell-time effects, whereas they reproduced 91-104% of the real age effects on duration.

### 3.10. Reorganization over seconds

Maps cluster over seconds beyond a stationary spectrum (**Fig. 6a**). Windowed coverage varied more in real than in surrogate data at every visit and window length (all 95% CIs excluded 1). The excess grew with window length, was largest in infancy (1.06-1.10 at 4 s) and was similar across conditions.

**Fig. 6.**
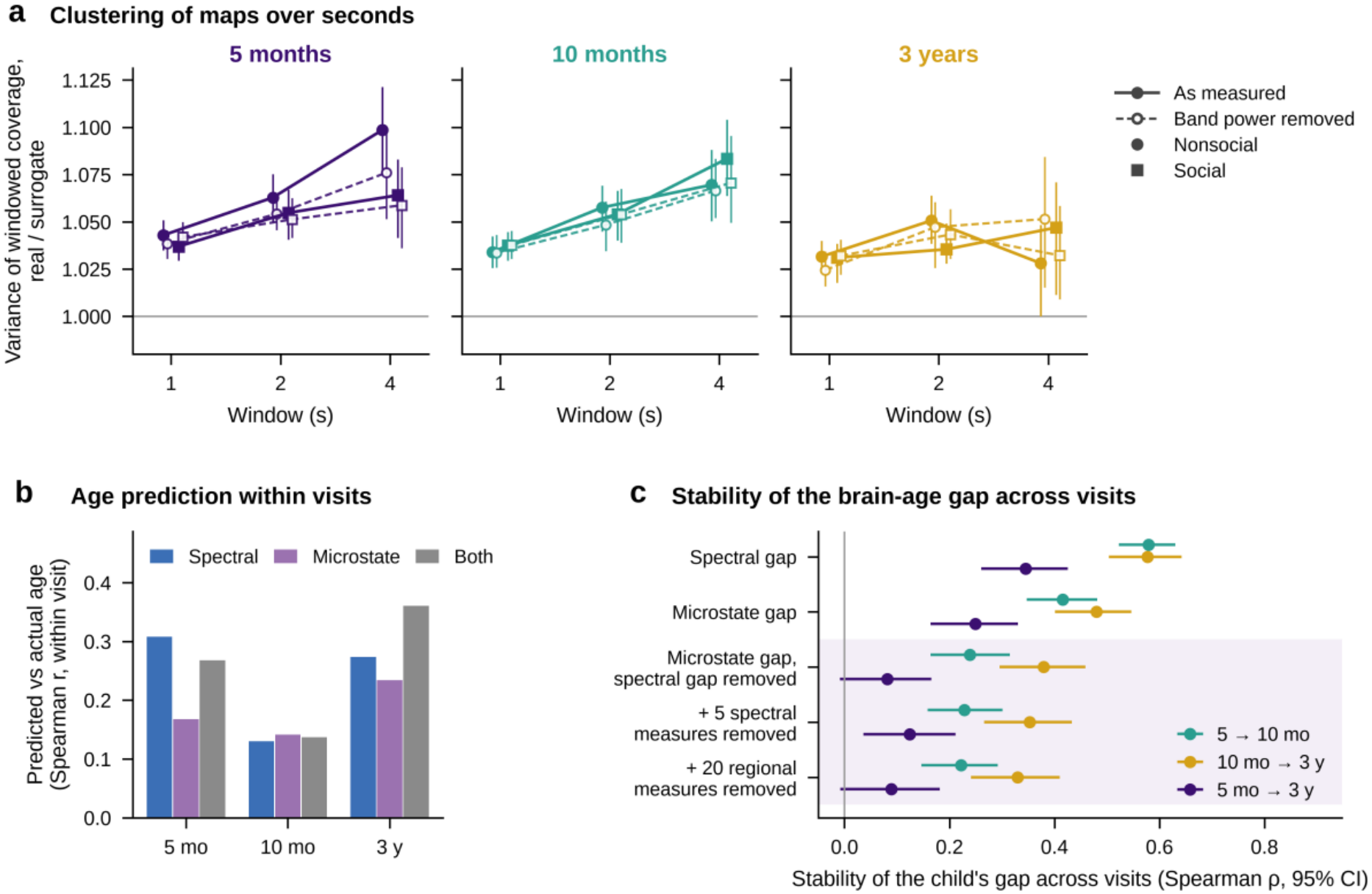
Microstate organization beyond the stationary spectrum. (a) Real-to-surrogate variance of windowed coverage (median, 95% CI) as measured (filled, solid) and after removing band-power fluctuations (open, dashed), for nonsocial (circles) and social (squares) viewing. (b) Within-visit age prediction (Spearman r) by feature set. (c) Across-visit stability of the brain-age gap (Spearman ρ, 95% CI); shaded rows, spectrally adjusted microstate gaps.

The excess is neither band power nor a trait. After removal of the variance predicted by band power, the excess remained at 1.02-1.08; band power accounted for up to 31% of it and close to none in most cells. The excess barely agreed between a child’s two conditions (p ≤ 0.14) or across visits (p ≤ 0.07).

### 3.11. A child-level microstate profile

The spectrum tracks age more closely (**Fig. 6b**). Predicted and actual age correlated at r = 0.78 for microstate features, 0.84 for spectral features, and 0.86 for both; within visits, spectral features performed better at 5m (0.31 vs 0.17) and 3y (0.27 vs 0.23), and similarly at 10m (0.13 vs 0.14).

A stable microstate component persists after conventional spectral adjustment. Spectral information accounted for approximately 46-62% of the microstate gap. The remainder was stable between adjacent visits even after whole-scalp and regional spectral measures were removed (5m to 10m, p = 0.22-0.24; 10m to 3y, p = 0.33-0.38; all 95% CIs excluded 0), but only weakly from 5 months to 3 years (p = 0.08-0.12; **Fig. 6c**; Supplementary Table S3).

Microstate maps resemble the main patterns of the cross-spectrum (Supplementary Fig. S4). Computed without reference to the maps, the leading eigenmodes of the average cross-spectrum closely matched S1, S4, S5, M7 and the Infant map (|r| = 0.94-0.98), and S2 and S3 lay almost entirely (99%) within the top three eigenmodes.

Eigenmode power tracks age more closely than microstates (Supplementary Results R10). Power along the eigenmodes predicted age at r = 0.92, compared with 0.78 for microstate features (within visits, Pearson r in this analysis, 0.21-0.35 vs 0.15-0.24), and adding microstate features to spectral and eigenmode features improved prediction only negligibly (within-visit r, +0.005; 95% CI 0.001 to 0.010).

The stable component is reproduced by the cross-spectrum (Supplementary Table S3). Adding eigenmode power to the spectral adjustment increased the share of the microstate gap removed from about half to 78%, leaving a remainder that was only weakly stable between adjacent visits (p = 0.20) and not from 5 months to 3 years (p = 0.08, 95% CI -0.01 to 0.17). Applied to each recording’s spectrum-preserving surrogate, the microstate model yielded a gap that closely tracked the real gap (p = 0.92) and was as stable across visits (p = 0.21-0.47, vs 0.24-0.48).

Removing the surrogate gap left a component that barely agreed between conditions (p = 0.07) or across visits (p = 0.03-0.11).

## 4. Discussion

In 1,875 children assessed up to three times between 5 months and 3 years of age, microstates changed markedly with age: an infant-specific map receded after 10 months, S2, S3 and M7 increased, and every map’s duration became shorter. These effects occurred within children and were robust. Almost all developmental findings were reproduced by surrogates that preserved only each recording’s multichannel cross-spectrum, a test that detected discrete switching contributing about 7.5% of the signal in the median simulated setting. Developmental changes in microstate measures can therefore largely be accounted for by the evolving cross-spectrum, without requiring discrete-state dynamics.

### 4.1. A shared repertoire with an infant-specific map

The repertoire of maps was largely stable across early childhood. Most maps corresponded closely to canonical adult maps, in line with longitudinal studies that recovered canonical-like maps from early infancy (Ghosh et al., 2025; Kelsey et al., 2026). M7, which corresponded to canonical map G, replicated only at 3 years and gained coverage after 10 months, as did a G-like map in those studies. In contrast to the replacement of map C after the first year reported by Ghosh et al. (2025), S5, which corresponds to C, was present at every age, a difference that may reflect the number of maps chosen in each study.

The clearest developmental change was in the Infant map, which matched no canonical adult map and declined after 10 months. This decline was graded rather than an abrupt disappearance. The Infant map replicated at 5 months and was recovered in every half-sample at 10 months, although the six- and seven-map solutions as a whole did not replicate at that age (68% and 64% of splits). It still covered about 5% of labeled time at 3 years, when it no longer replicated, and M7 covered about 6% at 5 months, before it replicated. Development is therefore best described as graded shifts in the prominence of spatial configurations rather than the emergence or disappearance of discrete states. For this reason, all ages and conditions were fit with one common template.

The Infant map also appears to be a distinct configuration rather than a transition between other maps or residual artifact. It was among the least blend-like maps, was not traversed between other maps more often than chance, was essentially unrelated to quality metrics (|p| ≤ 0.15), carried relatively more slow than fast power, and was reproduced by surrogates in which transient artifacts are destroyed (Supplementary Results R11). Kelsey et al. (2026) and Ghosh et al. (2025) also reported infant-only maps resembling the Infant map. Although these comparisons rest on visual inspection, an infant-specific configuration may be a reproducible feature of infant EEG.

### 4.2. Microstate development largely reflects the maturing spectrum

The decline of the Infant map coincided with the consolidation of the dominant rhythm, which emerges in the 6-9 Hz range toward the end of the first year (Marshall et al., 2002). A similar shift from theta toward alpha power was reported in frontal EEG from an earlier, partly overlapping YOUth sample (Hofstee et al., 2024). Between 10 months and 3 years, the peak height of the dominant rhythm rose from 0.17 to 0.29 log10 units, while the Infant map lost about a third of its share of labeled time. As the dominant rhythm becomes established, power appears to concentrate in the topographies that carry it, and the configuration characteristic of the young infant brain loses its share. Whole-scalp spectral measures explained little of this decline (Table 1), but surrogates that preserved the full cross-spectrum reproduced it almost exactly (-2.5 pp real vs -2.6 pp surrogate), so it is consistent with the maturing spectrum and does not require a change in discrete-state dynamics.

More broadly, converging analyses indicate that microstate development follows the developing spectrum. Most of the shortening of microstates in infancy accompanied the shift from slow to faster activity, and the continued shortening of S2, S3 and M7 after 10 months was fully accounted for by the spectrum. Shorter durations and more frequent occurrence of the maps corresponding to A and B (S3 and S2) have also been found longitudinally in other cohorts (Ghosh et al., 2025; Kelsey et al., 2026), where they were interpreted as faster, more efficient transitions between network states. The present results suggest that such changes largely reflect the accelerating dominant rhythm. Whole-scalp band power explained much less of the change in map composition, but the full cross-spectrum, which also specifies where on the scalp each frequency is expressed, reproduced it almost entirely. What develops, in this view, is which spatial patterns carry the brain’s power, rather than the stability or sequence of discrete states.

The real data were consistent with at most about 9% discrete switching under the simulated model. A smaller discrete component, which could still be functionally meaningful, cannot be excluded, particularly for the shortening of S3 and S4 after 10 months, which surrogates reproduced slightly less completely (91% and 95%). Because surrogates reproduce coverage effects even when they arise from discrete states, duration effects are the more informative test, and the real developmental changes in duration behaved like spectral change.

These results extend to early development the close link between microstates and oscillatory activity reported in adults (Jajcay & Hlinka, 2023; Milz et al., 2017; von Wegner et al., 2021), and they converge with adult work questioning whether microstates are discrete (Haydock et al., 2025; Mishra et al., 2020; Shaw et al., 2019). In adults, projecting the maps out of the EEG removes most spectral power, and microstate durations explain most between-person differences in alpha power (Zanesco & Perez, 2026). Here, the same projection removed an identical share of power in spectrum-preserving surrogates (Supplementary Results R7), so such associations are expected from the cross-spectrum alone. Developmental microstate studies should therefore report spectral measures alongside microstate measures and test any claim of dynamics beyond the spectrum against spectrum-preserving surrogates with positive controls.

### 4.3. Microstates within a coordination dynamics framework

These findings should not be interpreted to suggest that microstates are uninformative. Rather, they place them within a coordination dynamics account (Kelso, 2012; Tognoli & Kelso, 2014). Beyond the stationary spectrum, the dominant spatial pattern also fluctuated over seconds more than surrogates permitted, most strongly in infancy and independently of band power. This excess was small (3-10% of windowed variance), but it is the closest signature of metastable dynamics in these data. The long-range dependence and non-Markovian structure reported in adult microstate sequences (Gschwind et al., 2015; Van De Ville et al., 2010; von Wegner et al., 2017) could likewise be tested against spectrum-preserving surrogates, because Hurst-type dependence can arise in signals without long-range memory (von Wegner et al., 2018).

Within a coordination dynamics framework, microstate duration and occurrence have been proposed to index the balance between the stability and flexibility of large-scale coordination (Bagdasarov & Gaffrey, Under Review). In early childhood, testing this proposal requires accounting for the developing spectrum, because duration and occurrence largely tracked the dominant rhythm. Sequence-level measures (von Wegner et al., 2024), which the framework proposes as more direct indices of coordination, require longer continuous recordings than are typically obtainable in infants. Coordination can also be measured more directly as phase synchronization or coherence between regions, which also reorganizes across development (Thatcher et al., 2008; Uhlhaas et al., 2010). Passive viewing may also give brain activity less reason to reorganize from moment to moment than real-world interaction, so EEG collected during interactive settings such as caregiver-infant play (Phillips et al., 2023; Wass et al., 2018) may better reveal dynamics beyond the spectrum.

### 4.4. Microstates at the level of the individual child

Microstates also captured a stable, child-specific profile that conventional spectral measures miss. After these measures were removed, the remaining component of each child’s microstate profile was stable between adjacent visits (p = 0.22-0.38), modest compared with the test-retest reliability of microstate measures in adults (Antonova et al., 2022; Khanna et al., 2014; Kleinert et al., 2024; Liu et al., 2020) but notable given the months and the developmental change between visits. Two direct tests, however, showed that this component reflects the spatial organization of the spectrum rather than dynamics beyond it. Power along the leading eigenmodes of the cross-spectrum, which the maps closely resemble, removed most of it. The microstate profile of each recording’s spectrum-preserving surrogate reproduced it almost entirely. Microstates thus provide a compact summary of where on the scalp each frequency is expressed, information that whole-scalp band power and peak frequency do not capture, such as the emergence of a central rhythm distinct from posterior alpha (Marshall et al., 2002). The same information, however, is available directly from the cross-spectrum, which tracked age more closely than microstates did.

These results also bear on hypotheses linking specific maps to behavior. Because individual differences in microstate measures were stable, associations with behavioral or clinical outcomes remain informative. They would indicate, however, that the way a child’s oscillatory activity is distributed across the scalp relates to the outcome, not that a discrete brain state with a specific function is longer or more frequent. Testing whether an association survives adjustment for spectral measures, including cross-spectral eigenmodes or spectrum-preserving surrogates, and examining the profile across maps rather than a single map with an assumed function, would help distinguish these interpretations.

### 4.5. Limitations

Filtering at 1-20 Hz precluded examination of activity below 2 Hz or above 20 Hz (including gamma activity) and of the aperiodic component, which also changes markedly over this period (Wilkinson et al., 2024). Surrogates preserved the cross-spectrum within continuous runs of up to one minute, so “beyond the spectrum” refers to structure beyond stationary, linear dependencies within a run. The child-level surrogate test used one surrogate per recording, which if anything leaves part of the spectral component unremoved. The bound on discrete switching applies to the simulated model, and other mechanisms, such as switching locked to oscillatory phase (von Wegner et al., 2021), may be harder to detect. We examined solutions of up to seven maps, the range most microstate studies report, and larger solutions could reveal further maps, particularly at 3 years, where k = 7 was the only replicable value. Whether a map is present depends on the clustering solution, so its presence or absence does not by itself indicate a biologically meaningful change. A common template avoids the inflated group differences that arise when temporal measures are derived from separately estimated maps, although it can confound true topographic differences with temporal ones (Murphy et al., 2024). This risk was limited here, because the template included every map that replicated at any age. The replication criteria and the regions of practical equivalence were fixed in advance by convention, so conclusions near these thresholds, such as the absence of S4 at 3 years, should be read with caution. The 3-year visit spanned 2 to 5 years, so effects at this visit average over a wide age range, although age was modeled continuously. Each condition contributed 120 s, less than the 4 min at which most infant microstate measures reach stability (Bagdasarov, Brunet, et al., 2024), which may attenuate estimates of individual differences. Finally, recordings used 32 channels, the lowest density at which microstate measures closely match high-density estimates (Zhang et al., 2021), and were limited to passive viewing in a single community cohort of predominantly highly educated, high- income families in the Netherlands.

## 5. Conclusions

In early childhood, microstate configurations change substantially in their relative prominence and duration. Yet these developmental patterns are almost entirely reproduced by surrogates that preserve only the multichannel cross-spectrum. Cross-spectral eigenmodes, derived without reference to the maps, closely resemble microstate topographies, predict age more accurately, and account for most of the stable individual differences captured by microstate measures.

Together, these findings challenge the interpretation of developmental changes in microstate duration and coverage as direct evidence of maturing discrete network states. Apart from a small excess of slow fluctuations over seconds, much of the apparent temporal organization of microstates can emerge from the evolving spatial organization of oscillatory activity. Microstates may provide a useful summary of this organization, but interpreting their temporal properties as distinct neural dynamics requires evidence beyond what the cross-spectrum already captures.

Reporting the cross-spectrum alongside microstate measures, and testing claims of distinct dynamics against spectrum-preserving surrogates in time-locked designs and longer recordings, offers a clear path toward identifying what microstates add.

## Data availability

The data were obtained from the YOUth Cohort Study under a data use agreement that does not permit sharing with third parties. Data are available to qualified researchers through the YOUth data request procedure, subject to approval by the YOUth Data Management Committee. The analysis code is available at https://github.com/armenbagdasarov/paper-code.

## Declaration of generative AI and AI-assisted technologies in the manuscript preparation process

During the preparation of this work, the authors used Claude (Anthropic) to assist with writing the analysis scripts and creating the figures, and to check the scripts and ensure that the reported results were reproducible using them. After using this tool, the authors reviewed and edited the content as needed and take full responsibility for the content of the publication.

## CRediT authorship contribution statement

Armen Bagdasarov: Conceptualization, Methodology, Software, Formal analysis, Visualization, Writing - original draft, Writing - review and editing. Michael S. Gaffrey: Writing - review and editing.

## Declaration of competing interest

The authors declare no competing interests.

## Funding

This research did not receive any specific grant from funding agencies in the public, commercial, or not-for-profit sectors.

## Acknowledgments

We thank the children and families who participated in the YOUth Cohort Study. We also thank the YOUth Cohort Study team for data collection and for generously making the data available to researchers outside of the Netherlands. YOUth is funded through the Gravitation program of the Dutch Ministry of Education, Culture, and Science and the Netherlands Organization for Scientific Research (NWO grant number 024.001.003). A complete listing of the study investigators and study management can be found at https://www.uu.nl/en/research/youth-cohort-study/. YOUth investigators and management designed and implemented the study and/or provided data but did not necessarily participate in the analysis or writing of this report. This manuscript reflects the views of the authors and may not reflect the opinions or views of the YOUth study investigators or YOUth management.

## Notes

### Competing Interest Statement

The authors have declared no competing interest.

## References

1. Adibpour, P., Nasser, H., Pedoux, A., Devisscher, L., Elbaz, N., Ghozland, C., Hinnekens, E., Neumane, S., Kabdebon, C., Lefebvre, A., Kaminska, A., Hertz-Pannier, L., Heneau, A., Sibony, O., Alison, M., Delanoë, C., Delorme, R., Barbu-Roth, M., Biran, V., & Dubois, J. (2025). Characterizing the temporal dynamics and maturation of brain activity during sleep: An EEG microstate study in preterm and full-term infants. Imaging Neuroscience, 3, imag_a_00450. 10.1162/imag_a_00450

2. Antonova, E., Holding, M., Suen, H. C., Sumich, A., Maex, R., & Nehaniv, C. (2022). EEG microstates: Functional significance and short-term test-retest reliability. Neuroimage: Reports, 2(2), 100089. 10.1016/j.ynirp.2022.100089

3. Babadi, B., & Brown, E. N. (2014). A Review of Multitaper Spectral Analysis. IEEE Transactions on Biomedical Engineering, 61(5), 1555–1564. 10.1109/TBME.2014.2311996

4. Bagdasarov, A. (Under Review). Microstate Analysis Reporting System (MARS) for Resting-State EEG.

5. Bagdasarov, A., Brunet, D., Michel, C. M., & Gaffrey, M. S. (2024). Microstate Analysis of Continuous Infant EEG: Tutorial and Reliability. Brain Topography, 37(4), 496–513. 10.1007/s10548-024-01043-5

6. Bagdasarov, A., & Gaffrey, M. S. (Under Review). Rethinking EEG Microstates: A Coordination Dynamics Framework.

7. Bagdasarov, A., Markert, S., & Gaffrey, M. S. (2025). Infant EEG microstate dynamics relate to fine-grained patterns of infant attention during naturalistic play with caregivers. Proceedings of the National Academy of Sciences, 122(11), e2414636122. 10.1073/pnas.2414636122

8. Bagdasarov, A., Roberts, K., Bréchet, L., Brunet, D., Michel, C. M., & Gaffrey, M. S. (2022). Spatiotemporal dynamics of EEG microstates in four- to eight-year-old children: Age- and sex-related effects. Developmental Cognitive Neuroscience, 57, 101134. 10.1016/j.dcn.2022.101134

9. Bagdasarov, A., Roberts, K., Brunet, D., Michel, C. M., & Gaffrey, M. S. (2024). Exploring the Association Between EEG Microstates During Resting-State and Error-Related Activity in Young Children. Brain Topography, 37(4), 552–570. 10.1007/s10548-023-01030-2

10. Bell, M. A., & Cuevas, K. (2012). Using EEG to Study Cognitive Development: Issues and Practices. Journal of Cognition and Development, 13(3), 281–294. 10.1080/15248372.2012.691143

11. Bürkner, P.-C. (2017). brms: An R Package for Bayesian Multilevel Models Using Stan. Journal of Statistical Software, 80, 1–28. 10.18637/jss.v080.i01

12. Buzzell, G. A., Morales, S., Valadez, E. A., Hunnius, S., & Fox, N. A. (2023). Maximizing the potential of EEG as a developmental neuroscience tool. Developmental Cognitive Neuroscience, 60, 101201. 10.1016/j.dcn.2023.101201

13. Chang, C.-Y., Hsu, S.-H., Pion-Tonachini, L., & Jung, T.-P. (2020). Evaluation of Artifact Subspace Reconstruction for Automatic Artifact Components Removal in Multi-Channel EEG Recordings. IEEE Transactions on Biomedical Engineering, 67(4), 1114–1121. IEEE Transactions on Biomedical Engineering. 10.1109/TBME.2019.2930186

14. Custo, A., Van De Ville, D., Wells, W. M., Tomescu, M. I., Brunet, D., & Michel, C. M. (2017). Electroencephalographic Resting-State Networks: Source Localization of Microstates. Brain Connectivity, 7(10), 671–682. 10.1089/brain.2016.0476

15. Delorme, A., & Makeig, S. (2004). EEGLAB: An open source toolbox for analysis of single-trial EEG dynamics including independent component analysis. Journal of Neuroscience Methods, 134(1), 9–21. 10.1016/j.jneumeth.2003.10.009

16. Elhamiasl, M., Sanches Braga Figueira, J., Barry-Anwar, R., Pestana, Z., Keil, A., & Scott, L. S. (2024). The emergence of the EEG dominant rhythm across the first year of life. Cerebral Cortex, 34(1), bhad425. 10.1093/cercor/bhad425

17. Férat, V., Scheltienne, M., Brunet, D., Ros, T., & Michel, C. (2022). Pycrostates: A Python library to study EEG microstates. Journal of Open Source Software, 7(78), 4564. 10.21105/joss.04564

18. Férat, V., Seeber, M., Michel, C. M., & Ros, T. (2022). Beyond broadband: Towards a spectral decomposition of electroencephalography microstates. Human Brain Mapping, 43(10), 3047–3061. 10.1002/hbm.25834

19. Friedman, J. H., Hastie, T., & Tibshirani, R. (2010). Regularization Paths for Generalized Linear Models via Coordinate Descent. Journal of Statistical Software, 33, 1–22. 10.18637/jss.v033.i01

20. Gao, W., Alcauter, S., Smith, J. K., Gilmore, J. H., & Lin, W. (2015). Development of human brain cortical network architecture during infancy. Brain Structure and Function, 220(2), 1173–1186. 10.1007/s00429-014-0710-3

21. Ghosh, P., Donald, K. A., Polanczyk, G. V., Rodriguez, J. P., The Germina Project Team, The Khula Project Team, The LEAP 1kD EEG Working Group, Shephard, E., & Gabard- Durnam, L. J. (2025). Spatiotemporal dynamics of EEG microstate networks over the first two years of life: A multi-cohort longitudinal study. Imaging Neuroscience, 3, IMAG.a.59. 10.1162/IMAG.a.59

22. Gilmore, J. H., Knickmeyer, R. C., & Gao, W. (2018). Imaging structural and functional brain development in early childhood. Nature Reviews. Neuroscience, 19(3), 123–137. 10.1038/nrn.2018.1

23. Gramfort, A., Luessi, M., Larson, E., Engemann, D. A., Strohmeier, D., Brodbeck, C., Goj, R., Jas, M., Brooks, T., Parkkonen, L., & Hämäläinen, M. (2013). MEG and EEG data analysis with MNE-Python. Frontiers in Neuroscience, 7. 10.3389/fnins.2013.00267

24. Grayson, D. S., & Fair, D. A. (2017). Development of large-scale functional networks from birth to adulthood: A guide to the neuroimaging literature. *NeuroImage*, Functional Architecture of the Brain, 160, 15–31. 10.1016/j.neuroimage.2017.01.079

25. Gschwind, M., Michel, C. M., & Van De Ville, D. (2015). Long-range dependencies make the difference-Comment on “A stochastic model for EEG microstate sequence analysis.” NeuroImage, 117, 449–455. 10.1016/j.neuroimage.2015.05.062

26. Haydock, D., Kadir, S., Leech, R., Nehaniv, C. L., & Antonova, E. (2025). EEG microstate syntax analysis: A review of methodological challenges and advances. NeuroImage, 309, 121090. 10.1016/j.neuroimage.2025.121090

27. Hermans, T., Khazaei, M., Raeisi, K., Croce, P., Tamburro, G., Dereymaeker, A., De Vos, M., Zappasodi, F., & Comani, S. (2023). Microstate Analysis Reflects Maturation of the Preterm Brain. Brain Topography. 10.1007/s10548-023-01008-0

28. Hill, A. T., Bailey, N. W., Zomorrodi, R., Hadas, I., Kirkovski, M., Das, S., Lum, J. A. G., & Enticott, P. G. (2023). EEG microstates in early-to-middle childhood show associations with age, biological sex, and alpha power. Human Brain Mapping, 44(18), 6484–6498. 10.1002/hbm.26525

29. Hoerl, A. E., & Kennard, R. W. (1970). Ridge Regression: Biased Estimation for Nonorthogonal Problems. Technometrics, 12(1), 55–67. 10.2307/1267351

30. Hofstee, M., Endendijk, J., Huijding, J., van der Velde, B., Vidal, J., & Deković, M. (2024). Maturational changes in frontal EEG alpha and theta activity from infancy into early childhood and the relation with self-regulation in boys and girls. Developmental Cognitive Neuroscienceona, 70, 101445. 10.1016/j.dcn.2024.101445

31. Jajcay, N., & Hlinka, J. (2023). Towards a dynamical understanding of microstate analysis of M/EEG data. NeuroImage, 281, 120371. 10.1016/j.neuroimage.2023.120371

32. Johnson, M. H. (2001). Functional brain development in humans. Nature Reviews Neuroscience, 2(7), 475–483. 10.1038/35081509

33. Jones, E. J. H., Venema, K., Lowy, R., Earl, R. K., & Webb, S. J. (2015). Developmental changes in infant brain activity during naturalistic social experiences. Developmental Psychobiology, 57(7), 842–853. 10.1002/dev.21336

34. Kelsey, C., Sacks, D. D., Abron, A., Vartany, P., Mulligan, K., Bosquet Enlow, M., & Nelson, C. A. (2026). The development of electroencephalography microstates from infancy into middle childhood and their associations with behavior. Developmental Psychology. 10.1037/dev0002183

35. Kelso, J. A. S. (2012). Multistability and metastability: Understanding dynamic coordination in the brain. Philosophical Transactions of the Royal Society B: Biological Sciences, 367(1591), 906–918. 10.1098/rstb.2011.0351

36. Khanna, A., Pascual-Leone, A., & Farzan, F. (2014). Reliability of Resting-State Microstate Features in Electroencephalography. PLOS ONE, 9(12), e114163. 10.1371/journal.pone.0114163

37. Khanna, A., Pascual-Leone, A., Michel, C. M., & Farzan, F. (2015). Microstates in resting-state EEG: Current status and future directions. Neuroscience & Biobehavioral Reviews, 49, 105–113. 10.1016/j.neubiorev.2014.12.010

38. Khazaei, M., Raeisi, K., Croce, P., Tamburro, G., Tokariev, A., Vanhatalo, S., Zappasodi, F., & Comani, S. (2021). Characterization of the Functional Dynamics in the Neonatal Brain during REM and NREM Sleep States by means of Microstate Analysis. Brain Topography, 34(5), 555–567. 10.1007/s10548-021-00861-1

39. Kleinert, T., Koenig, T., Nash, K., & Wascher, E. (2024). On the Reliability of the EEG Microstate Approach. Brain Topography, 37(2), 271–286. 10.1007/s10548-023-00982-9

40. Kruschke, J. K. (2018). Rejecting or Accepting Parameter Values in Bayesian Estimation. Advances in Methods and Practices in Psychological Science, 1(2), 270–280. 10.1177/2515245918771304

41. Lee, T.-W., Girolami, M., & Sejnowski, T. J. (1999). Independent Component Analysis Using an Extended Infomax Algorithm for Mixed Subgaussian and Supergaussian Sources. Neural Computation, 11(2), 417–441. 10.1162/089976699300016719

42. Lehmann, D., Ozaki, H., & Pal, I. (1987). EEG alpha map series: Brain micro-states by space- oriented adaptive segmentation. Electroencephalography and Clinical Neurophysiology, 67(3), 271–288. 10.1016/0013-4694(87)90025-3

43. Liu, J., Xu, J., Zou, G., He, Y., Zou, Q., & Gao, J.-H. (2020). Reliability and Individual Specificity of EEG Microstate Characteristics. Brain Topography, 33(4), 438–449. 10.1007/s10548-020-00777-2

44. Marriott Haresign, I., Phillips, E., Whitehorn, M., Noreika, V., Jones, E. J. H., Leong, V., & Wass, S. V. (2021). Automatic classification of ICA components from infant EEG using MARA. Developmental Cognitive Neuroscience, 52, 101024. 10.1016/j.dcn.2021.101024

45. Marshall, P. J., Bar-Haim, Y., & Fox, N. A. (2002). Development of the EEG from 5 months to 4 years of age. Clinical Neurophysiology, 113(8), 1199–1208. 10.1016/S1388-2457(02)00163-3

46. McDevitt, K. L., & Gartstein, M. A. (2025). Microstate analysis in infancy: Examining infant brain at rest and during experimental tasks. Brain and Cognition, 188, 106333. 10.1016/j.bandc.2025.106333

47. Michel, C. M., & Bréchet, L. (2026). EEG microstates: From methodological foundations to clinical translation. Trends in Neurosciences, 49(6), 433–449. 10.1016/j.tins.2026.04.003

48. Michel, C. M., & Brunet, D. (2019). EEG Source Imaging: A Practical Review of the Analysis Steps. Frontiers in Neurology, 10. 10.3389/fneur.2019.00325

49. Michel, C. M., & Koenig, T. (2018). EEG microstates as a tool for studying the temporal dynamics of whole-brain neuronal networks: A review. *NeuroImage*, Brain Connectivity Dynamics, 180, 577–593. 10.1016/j.neuroimage.2017.11.062

50. Milz, P., Pascual-Marqui, R. D., Achermann, P., Kochi, K., & Faber, P. L. (2017). The EEG microstate topography is predominantly determined by intracortical sources in the alpha band. NeuroImage, 162, 353–361. 10.1016/j.neuroimage.2017.08.058

51. Mishra, A., Englitz, B., & Cohen, M. X. (2020). EEG microstates as a continuous phenomenon. NeuroImage, 208, 116454. 10.1016/j.neuroimage.2019.116454

52. Mullen, T. R., Kothe, C. A. E., Chi, Y. M., Ojeda, A., Kerth, T., Makeig, S., Jung, T.-P., & Cauwenberghs, G. (2015). Real-time neuroimaging and cognitive monitoring using wearable dry EEG. IEEE Transactions on Biomedical Engineering, 62(11), 2553–2567. IEEE Transactions on Biomedical Engineering. 10.1109/TBME.2015.2481482

53. Mundlak, Y. (1978). On the Pooling of Time Series and Cross Section Data. Econometrica, 46(1), 69–85. 10.2307/1913646

54. Murphy, M., Wang, J., Jiang, C., Wang, L. A., Kozhemiako, N., Wang, Y., Wang, J., Jiang, C., Gai, G., Zou, K., Wang, Z., Yu, X., Wang, G., Tan, S., Murphy, M., Hall, M. H., Zhu, W., Zhou, Z., Shen, L., … the GRINS Consortium. (2024). A Potential Source of Bias in Group-Level EEG Microstate Analysis. Brain Topography, 37(2), 232–242. 10.1007/s10548-023-00992-7

55. Noreika, V., Georgieva, S., Wass, S., & Leong, V. (2020). 14 challenges and their solutions for conducting social neuroscience and longitudinal EEG research with infants. Infant Behavior and Development, 58, 101393. 10.1016/j.infbeh.2019.101393

56. Onland-Moret, N. C., Buizer-Voskamp, J. E., Albers, M. E. W. A., Brouwer, R. M., Buimer, E. E. L., Hessels, R. S., de Heus, R., Huijding, J., Junge, C. M. M., Mandl, R. C. W., Pas, P., Vink, M., van der Wal, J. J. M., Hulshoff Pol, H. E., & Kemner, C. (2020). The YOUth study: Rationale, design, and study procedures. Developmental Cognitive Neuroscience, 46, 100868. 10.1016/j.dcn.2020.100868

57. Pascual-Marqui, R. D., Michel, C. M., & Lehmann, D. (1995). Segmentation of brain electrical activity into microstates: Model estimation and validation. IEEE Transactions on Biomedical Engineering, 42(7), 658–665. IEEE Transactions on Biomedical Engineering. 10.1109/10.391164

58. Phillips, E. A. M., Goupil, L., Whitehorn, M., Bruce-Gardyne, E., Csolsim, F. A., Marriott- Haresign, I., & Wass, S. V. (2023). Proactive or reactive? Neural oscillatory insight into the leader–follower dynamics of early infant–caregiver interaction. Proceedings of the National Academy of Sciences, 120(15), e2122481120. 10.1073/pnas.2122481120

59. Prichard, D., & Theiler, J. (1994). Generating surrogate data for time series with several simultaneously measured variables. Physical Review Letters, 73(7), 951–954. 10.1103/PhysRevLett.73.951

60. Rošťáková, Z., & Rosipal, R. (2026). Equivalence of modified k-means and tensor decomposition in EEG microstates: Implications for analysis and interpretation. NeuroImage, 334, 121962. 10.1016/j.neuroimage.2026.121962

61. Shaw, S. B., Dhindsa, K., Reilly, J. P., & Becker, S. (2019). Capturing the Forest but Missing the Trees: Microstates Inadequate for Characterizing Shorter-Scale EEG Dynamics. Neural Computation, 31(11), 2177–2211. 10.1162/neco_a_01229

62. Thatcher, R. W., North, D. M., & Biver, C. J. (2008). Development of cortical connections as measured by EEG coherence and phase delays. Human Brain Mapping, 29(12), 1400–1415. 10.1002/hbm.20474

63. Theiler, J., Eubank, S., Longtin, A., Galdrikian, B., & Doyne Farmer, J. (1992). Testing for nonlinearity in time series: The method of surrogate data. Physica D: Nonlinear Phenomena, 58(1), 77–94. 10.1016/0167-2789(92)90102-S

64. Thomson, D. J. (1982). Spectrum estimation and harmonic analysis. Proceedings of the IEEE, 70(9), 1055–1096. 10.1109/PROC.1982.12433

65. Tognoli, E., & Kelso, J. A. S. (2014). The Metastable Brain. Neuron, 81(1), 35–48. 10.1016/j.neuron.2013.12.022

66. Uhlhaas, P. J., Roux, F., Rodriguez, E., Rotarska-Jagiela, A., & Singer, W. (2010). Neural synchrony and the development of cortical networks. Trends in Cognitive Sciences, 14(2), 72–80. 10.1016/j.tics.2009.12.002

67. Ünsal, E., Duygun, R., Yemeniciler, İ., Bingöl, E., Ceran, Ö., & Güntekin, B. (2024). From Infancy to Childhood: A Comprehensive Review of Event- and Task-Related Brain Oscillations. Brain Sciences, 14(8), 837. 10.3390/brainsci14080837

68. Van De Ville, D., Britz, J., & Michel, C. M. (2010). EEG microstate sequences in healthy humans at rest reveal scale-free dynamics. Proceedings of the National Academy of Sciences, 107(42), 18179–18184. 10.1073/pnas.1007841107

69. von Wegner, F., Bauer, S., Rosenow, F., Triesch, J., & Laufs, H. (2021). EEG microstate periodicity explained by rotating phase patterns of resting-state alpha oscillations. NeuroImage, 224, 117372. 10.1016/j.neuroimage.2020.117372

70. von Wegner, F., Hermann, G., Tödt, I., Todtenhaupt, I. K., & Laufs, H. (2025). Higher-order EEG microstate syntax and surrogate testing. Computers in Biology and Medicine, 193, 110367. 10.1016/j.compbiomed.2025.110367

71. von Wegner, F., Laufs, H., & Tagliazucchi, E. (2018). Mutual information identifies spurious Hurst phenomena in resting state EEG and fMRI data. Physical Review E, 97(2). 10.1103/PhysRevE.97.022415

72. von Wegner, F., Tagliazucchi, E., & Laufs, H. (2017). Information-theoretical analysis of resting state EEG microstate sequences—Non-Markovianity, non-stationarity and periodicities. NeuroImage, 158, 99–111. 10.1016/j.neuroimage.2017.06.062

73. von Wegner, F., Wiemers, M., Hermann, G., Tödt, I., Tagliazucchi, E., & Laufs, H. (2024). Complexity Measures for EEG Microstate Sequences: Concepts and Algorithms. Brain Topography, 37(2), 296–311. 10.1007/s10548-023-01006-2

74. Wass, S. V., Clackson, K., Georgieva, S. D., Brightman, L., Nutbrown, R., & Leong, V. (2018). Infants’ visual sustained attention is higher during joint play than solo play: Is this due to increased endogenous attention control or exogenous stimulus capture? Developmental Science, 21(6), e12667. 10.1111/desc.12667

75. Wilkinson, C. L., Yankowitz, L. D., Chao, J. Y., Gutiérrez, R., Rhoades, J. L., Shinnar, S., Purdon, P. L., & Nelson, C. A. (2024). Developmental trajectories of EEG aperiodic and periodic components in children 2–44 months of age. Nature Communications, 15(1), 5788. 10.1038/s41467-024-50204-4

76. Zanesco, A. P., & Perez, R. A. (2026). Macroscale dynamics of EEG microstates constitute the periodic and aperiodic features of the neural power spectrum (p. 2026.07.28.741333). bioRxiv. 10.64898/2026.07.28.741333

77. Zhang, K., Shi, W., Wang, C., Li, Y., Liu, Z., Liu, T., Li, J., Yan, X., Wang, Q., Cao, Z., & Wang, G. (2021). Reliability of EEG microstate analysis at different electrode densities during propofol-induced transitions of brain states. NeuroImage, 231, 117861. 10.1016/j.neuroimage.2021.117861

