## Supplementary Materials for "EEG Microstate Development in Early Childhood Tracks the Spatial Reorganization of a Maturing Brain Rhythm"

#### S1. Participants and EEG acquisition

Data were drawn from the Baby and Child cohort of the YOUth Cohort Study, a population-based longitudinal study in Utrecht, the Netherlands (Onland-Moret et al., 2020). Children were assessed at three visits: at approximately 5 months (5m; 4 to <7 months), 10 months (10m; 9 to <12 months) and 3 years (3y; 24 to <60 months) of age.

In addition to the cohort’s criteria, children from multiple births were excluded, as were visits outside the age windows.

Children sat on a caregiver’s lap or in a highchair approximately 65 cm from a 23-inch monitor (LG 23MB35PM-B; 1920 × 1080 pixels, 60 Hz), and caregivers were instructed not to interact with the child. Two sets of 60-s videos were presented: nonsocial videos of moving toys without people (Jones et al., 2015) and social videos of women singing Dutch nursery rhymes (developed by S. Hunnius and colleagues). Each set was shown three times in alternation, with a randomized starting condition and a 1-s black screen between sets, yielding a session of approximately 6 min and up to 180 s per condition. Stimuli were presented with Psychtoolbox-3 in MATLAB. EEG was recorded continuously at 2,048 Hz from 32 scalp electrodes positioned according to the international 10-20 system (ActiveTwo, BioSemi), with the CMS/DRL electrodes near Cz as the online reference; electrode offsets were kept below 20 mV. Equipment and stimuli were identical at all visits. Because neither condition involves a task, both were treated as passive-viewing, resting-state-like recordings.

#### S2. Preprocessing and quality control

Data were processed in MATLAB R2024b with EEGLAB v2026.0.0. After import, external electrodes were removed and the data were downsampled to 256 Hz. Each video block was defined from its onset marker to the onset of the next block. Experimenter-initiated pauses were excised, residual pieces shorter than 10 s were discarded, and each block was truncated to its first 60 s of clean data, the duration of one video set. Blocks were then concatenated in their recorded order, retaining condition labels, so that the full session could be cleaned as a single recording.

The concatenated data were band-pass filtered at 1-20 Hz (zero-phase windowed-sinc FIR filters, pop_eegfiltnew; high-pass and low-pass applied separately). Bad channels were identified in 1-s windows: a channel failed a window if any sample exceeded ±250 µV, any sample-to-sample difference exceeded 50 µV, or its range remained below 1 µV for at least half the window. Channels failing more than 30% of windows were interpolated with spherical splines, and the data were re-referenced to the common average.

Independent component analysis (ICA) was trained on a copy of the data cleaned with artifact subspace reconstruction (ASR; clean_rawdata, burst criterion 20 with burst removal, window criterion 0.25; Mullen et al., 2015). Extended Infomax ICA (Lee et al., 1999) was computed on this copy, and artifactual components were identified with iMARA, a classifier trained on infant EEG (Marriott Haresign et al., 2021). The unmixing matrix was then applied to the data before ASR and the artifactual components were removed, so the analyzed data contain no samples altered or removed by ASR. iMARA was also applied at 3 years. No component classifier has been trained on toddler EEG (MARA and related tools were trained on adult data), so iMARA was the closest available match, and applying one pipeline at every age prevents differences in preprocessing from masquerading as developmental effects.

After ICA, the data were separated into social and nonsocial blocks. Each block was segmented separately into non-overlapping 1-s epochs, so that no epoch spanned the boundary between two blocks; epochs were then concatenated by condition and re-referenced to the average, and each epoch retained the index of its source block. Epochs were screened in two passes per condition. First, epochs in which any of six frontal channels (Fp1/2, AF3/4, F7/8) exceeded ±150 µV were flagged as ocular artifacts. Second, a channel was marked bad within an epoch if it exceeded ±150 µV, showed improbable activity (joint probability >3 SD, within and across channels) or had a peak-to-peak amplitude >100 µV within any 250-ms window (moving in one-sample steps). Epochs with four or more bad channels were flagged, and in the remaining epochs bad channels were interpolated within that epoch only (TBT; Ben-Shachar, 2020). Flagged epochs were retained at this stage and excluded at trimming (below).

Quality control was performed in R (v4.6.1). In a first stage, a recording was retained if it contained at least 120 s of data after pause removal, no more than five bad channels, at least 60 s of data after ASR (an index of the extent of burst contamination), at least 50% of variance retained after component removal, and at least 120 unflagged epochs per condition. Recordings that failed preprocessing were excluded. Where a child had two recordings at one visit, we retained the recording whose condition order matched the child’s recording at another visit (5m against 10m, 10m against 5m, and 3y against 10m and then 5m), or otherwise the recording with more clean data.

Because the number and stability of microstate maps depend on the amount of data, each condition was trimmed to its first 120 unflagged epochs in temporal order (120 s of the up to 180 s presented). The original index and source block of each retained epoch were stored, so that subsequent analyses joined epochs only where the recording was truly continuous and never created transitions across removed data.

In a second stage, six metrics computed on the trimmed data targeted artifacts that specifically distort scalp topographies. Global field power (GFP) was defined as the spatial standard deviation across channels at each sample (average reference), and global map dissimilarity (GMD) as the root-mean-square difference between consecutive GFP-normalized maps. The metrics were the ratio of the maximum to the median channel root-mean-square amplitude (residual noisy channel), the ratio of maximum to median GFP (transient artifact), mean GMD, the GFP-GMD correlation, mean GMD into and out of GFP peaks (topographic instability at moments of high signal-to-noise ratio) and the number of GFP peaks per epoch. Each metric was expressed as a robust z-score (median and scaled median absolute deviation) within visit, pooling conditions. Recordings with $|z| > 3.5$ on at least two metrics in either condition were flagged, and the child was excluded from both conditions at that visit, so that every retained child-visit contributed paired social and nonsocial data. The threshold and the two-metric rule were set from the metric distributions before any microstate analysis.

#### S3. Microstate segmentation

Microstate analyses were conducted with Pycrostates (v0.7.0.dev0, commit d81233a; Férat et al., 2022) and MNE-Python v1.13.2 (Gramfort et al., 2013) in Python 3.11. All recordings were spatially filtered (Michel & Brunet, 2019) with a single shared adjacency matrix, ensuring an identical neighbor structure across recordings. Map polarity was ignored throughout.

For each recording and condition, GFP peaks were extracted (minimum separation, three samples). Fifty random subsets, jointly covering 95% of the peaks, were each clustered with polarity-invariant modified k-means (Pascual-Marqui et al., 1995; 50 initializations) for $k = 4$-$7$, yielding $50 \times k$ maps per recording and k.

Following the two-stage approach implemented in Cartool (Bagdasarov, Brunet, et al., 2024), individual maps were pooled across recordings and conditions, so that every child contributed equally irrespective of the number of GFP peaks and both conditions were described by the same maps. Each group-level fit comprised two passes: 100 subsets covering 95% of the pooled maps were clustered (50 initializations each), and the resulting centroids were clustered again. Because more children were assessed at 5m than at 3y, the primary template was age-balanced: each of 50 draws comprised all 820 sessions from 3y and 820 sessions sampled at random from each of 5m and 10m, and the 50 draw-level templates were clustered at the same k into a consensus template. Age-specific templates matched for sample size were obtained in the same way from the 5m and 10m recordings of each draw. As a sensitivity analysis, the consensus was repeated with 50 draws in which each child contributed at most one visit (625 children per visit, the largest sample for which this was possible).

Fit-based criteria such as the meta-criterion select k according to how well maps describe the data rather than whether they replicate across samples, and k-means returns k maps whether or not the data contain k distinct states. We therefore defined a map as present at a given age if it was reproduced by independent groups of children of that age. For each age, a pool of 820 children (all children at 3y and a fixed random sample at 5m and at 10m) was randomly split into halves ($n = 410$ each) 25 times, yielding 50 half-sample templates per age for each k from 4 to 7 (600 group-level fits). A value of k was considered replicable at an age if, in at least 90% of splits, every map in one half had a one-to-one match in the other half at $|r| \geq 0.80$. A map was considered present at an age if it was recovered at $|r| \geq 0.80$ in at least 90% of half-sample templates at a replicable k. These criteria were specified before the splits were performed.

To describe all recordings with a common set of maps, and thus to track each map across development instead of comparing age-specific solutions, we assembled a single template comprising every map identified at any age: S1-S5 from the age-balanced consensus at $k = 5$, the Infant map as the mean of the additional map in the 5m and 10m size-matched consensus templates at $k = 6$, and M7 as the additional map in the 3-year consensus template at $k = 6$. Because k-means returns maps in arbitrary order, the shared maps were matched one-to-one to a fixed reference template and named after it. When the assembled maps were used to initialize a further k-means fit to all individual maps, they changed little ($|r| = 0.982$-$0.999$ for six maps; 0.860 for S4), and the assembled template explained nearly as much variance as an unconstrained $k = 7$ solution (0.711 vs 0.716). To relate the maps to the literature, each was compared with the seven adult maps (Custo et al., 2017) by spatial correlation in the Microstate Template Explorer (Koenig et al., 2024). The data-driven labels were retained, because a one-to-one renaming would overstate the weaker correspondences.

#### S4. Backfitting and microstate measures

Each recording was spatially filtered as above and divided by its median GFP, so that between-child differences in amplitude (for example, from skull thickness or cap fit) did not influence the measures. Each sample was assigned to the template map with the highest absolute spatial correlation; samples whose best match fell below $|r| = 0.50$ were left unlabeled, so that noise and transitions between maps were not forced into a map. Labels were temporally smoothed (Besag smoothing; $\lambda = 10$, ±3 samples [11.7 ms], i.e., a 7-sample [27.3 ms] window) to suppress noise-driven label changes, segments shorter than 7 samples (27.3 ms) were reassigned to adjacent segments, and segments truncated by the beginning or end of a continuous run were discarded because their true duration is unknown. Each continuous run of data was backfit separately, so that no segment or transition spanned removed data.

For each map and recording, we computed coverage (the proportion of labeled time assigned to the map), mean duration (mean segment length, ms) and occurrence (number of segments per second of labeled time). Coverage approximates the product of duration and occurrence, so a change in coverage may reflect either. We also recorded the global explained variance (GEV) of the template and the proportion of unlabeled samples. As a robustness check, all recordings were additionally backfit with the five shared maps alone (S1-S5; $k = 5$ age-balanced template) using identical settings.

#### S5. Microstate Analysis Reporting System (MARS) for Resting-State EEG

Microstate analysis parameters, reported with the Microstate Analysis Reporting System (MARS) for Resting-State EEG (Bagdasarov, Under Review; https://armenbagdasarov.github.io/mars/):

Section 1 — Toolbox

Toolbox(es) used: Pycrostates

If multiple selected, which toolbox was used for which step?: Pycrostates for all steps; age-balanced consensus template combined with custom code.

Version(s): v0.7.0.dev0 (commit d81233a)

Section 2 — Preprocessing

Channel count: 32

Reference scheme: Average

Sampling rate (Hz): 256

Band-pass filter range (Hz): 1–20

Spatial filter applied?: Applied to preprocessed data (used for both clustering and backfitting)

Eye artifacts addressed?: Yes

Method: ICA

Data continuity: Discontinuous — epoch rejection; Discontinuous — concatenated segments/conditions; Discontinuous — breaks removed

Data length: Same length for all participants

Duration (seconds): 120

If data length differs by condition or group, report separately: 120 seconds per condition (social and nonsocial)

Link to full preprocessing pipeline/code: https://github.com/armenbagdasarov

#### Section 3 — Clustering

Algorithm: Modified k-means

Polarity treatment: Ignore

Clustering stages: Two-stage clustering (individual-level, then group-level)

*Individual-level clustering*

Restarts: 50

Resampling applied?: Yes

Number of epochs: 50

Number of time frames: Varies (set by coverage)

Percentage / data coverage: 95%

Clustering done on GFP peaks only, or on all data?: GFP peaks only

Range of k explored: 4–7

*Group-level clustering*

Restarts: 50

Resampling applied?: Yes

Number of epochs: 100

Number of time frames: Varies (set by coverage)

Percentage / data coverage: 95%

Range of k explored: 4–7

k-selection: Range of k explored and reported for multiple solutions; Split-half replication: k was considered replicable at an age if, in ≥90% of 25 random splits of 820 children, every map in one half matched a map in the other ($|r| \geq 0.80$)

Clustering GEV (%): Not applicable: the final template was assembled from several solutions. See backfitting GEV (63.3%).

Computed over: N/A

#### Section 4 — Backfitting

Template used: Grand-mean template (i.e., across groups/conditions)

Data normalized before backfitting?: Yes

Method: Median GFP

Windowed/penalty-based smoothing applied?: Yes

Window size (ms): 27.3 (±11.7)

Smoothing weight/penalty factor: $\lambda = 10$ (Besag)

Minimum-segment-duration rejection applied?: Yes

Threshold (ms): 27.3

Were discontinuity boundaries excluded from transition/duration calculations?: Yes

Correlation threshold applied for labeling?: Yes

Threshold value: $|r| \geq 0.50$

% of data left unlabeled (if applicable): 7.6 ± 1.6 %

Backfitting GEV (%): 63.3 ± 3.0 (5m 62.6 ± 3.5; 10m 63.5 ± 2.8; 3y 64.0 ± 2.2)

Computed over: All timepoints

Section 5 — Cross-study map comparison

Were maps compared to previously published templates?: Yes

Citation for reference set/study used: Custo et al. (2017) seven canonical adult maps, compared by spatial correlation.

Was the EEG-Meta-Microstates tool used for this comparison?: No

Were your template maps contributed to the EEG-Meta-Microstates database?: Not yet, planning to

Section 6 — Source localization

Was source localization performed?: No

#### S6. Statistical models

Each combination of map and measure was modeled separately (7 maps × 3 measures = 21 models). Because coverage values sum to 100%, an increase in one map necessarily entails decreases in others; coverage was therefore modeled after a centered log-ratio (clr) transformation across the seven maps, which expresses each map relative to the geometric mean of all maps (one exact zero was replaced with $10^{-4}$ before closure). Duration and occurrence were log-transformed because both are right-skewed and change proportionally. Recordings in which a map did not occur were excluded from that map’s duration and occurrence models. All outcomes were z-scored, so that the priors were equally weakly informative across outcomes.

Bayesian multilevel models were fit in brms (v2.23.0) with the cmdstanr backend to Stan (CmdStan v2.40.0; Bürkner, 2017) in R (v4.6.1). Fixed effects comprised condition × sex × age, with condition and sex coded -0.5/+0.5 so that each main effect is averaged over the other factor. Age was modeled as a natural cubic spline of log age (centered at 11.34 months) with interior knots at 8 and 18 months, between visits; this allows the rate of change to differ between infancy and toddlerhood and includes a linear effect of log age as a special case. Random effects comprised child-level intercepts, condition effects and age slopes with their correlations, and child-by-visit intercepts, because the social and nonsocial recordings at a visit share a session, cap placement, and day. The residual standard deviation was allowed to vary by visit. Priors were $N(0, 1)$ for fixed effects, Exponential(1) for random-effect standard deviations and LKJ(2) for correlation matrices. Each model was run with four chains of 5,000 iterations (1,000 warm-up), thinned to 4,000 post-warm-up draws (adapt_delta = 0.95; maximum tree depth, 12). The spline model was preferred over a model linear in log age on the basis of leave-one-out cross-validation (superior in 14 of 21 models, equivalent in 6 and inferior in 1, S3 occurrence) and agreement with the observed means. All population-level parameters had $\hat{R} \leq 1.01$.

From population-level predictions at the mean age of each visit (5.4, 10.3 and 43.5 months), we derived the condition effect (social - nonsocial) and the sex effect (male - female) at each visit, and age-related change from 5m to 10m and from 10m to 3y. Effects are reported as posterior medians with 95% credible intervals (CrI). Effects on duration and occurrence are expressed as percentage change. Effects on coverage are expressed in percentage points (pp) of labeled time, obtained by applying the softmax function to the seven clr predictions draw by draw; because these draws originate from separate models, the resulting intervals are approximate.

#### S7. Robustness analyses

The effects of age, condition and sex were evaluated with five checks, each using the primary model and settings unless otherwise stated.

1. Recording quality: Models were refit with five preprocessing indices as covariates: variance retained after ICA, number of components removed, number of bad channels, proportion of data removed by ASR and proportion of epochs flagged.
2. Template: Models for S1-S5 were refit on the five-map backfit to test whether the effects depended on including the Infant map and M7.
3. Practical significance: Regions of practical equivalence (ROPE; Kruschke, 2018) were defined before inspecting the results: ±0.5 pp for coverage and ±2% for duration and occurrence, with a standardized ROPE of ±0.1 SD as a secondary criterion. Effects were classified as meaningful if at least 95% of the posterior lay outside the ROPE on one side, and as negligible if at least 95% lay within it.
4. Attrition: Children who returned for a later visit were compared with those who did not on their earlier-visit measures (5m to 10m, 659 vs 634 children; 5m to 3y, 484 vs 809; 10m to 3y, 430 vs 640), using Cohen’s d with bootstrap 95% confidence intervals (CIs) and false discovery rate (FDR)-corrected tests (Benjamini & Hochberg, 1995), and using cross-validated L2-regularized logistic regression to predict return from the complete profile (area under the curve, AUC; 5 folds × 10 repeats; compared with 200 label permutations).
5. Within-child change: Because children differed in which visits they attended, age effects could partly reflect differences between children assessed at different ages. Models were

refit on the 265 children with all three visits and, in the full sample, augmented with each child’s mean of the age-spline terms (a Mundlak, or correlated random-effects, specification; Mundlak, 1978), so that the spline terms estimate within-child change.

#### S8. Spectral analysis

Spectra were computed from the epochs used for microstate analysis (average reference, 32 channels, without spatial filtering). Epochs were concatenated only where continuous and divided into non-overlapping 2-s windows (0.5-Hz resolution; median, 57-58 windows per recording; minimum, 47). Power spectra were estimated per window with a multitaper method (three Slepian tapers) and averaged, for the whole scalp and for frontal, central, temporal and posterior regions. Analyses were restricted to 2-18 Hz, within the flat portion of the 1-20 Hz passband.

The primary measure was relative band power, defined as each band’s proportion of total 2-18 Hz power: slow (2-4 Hz), theta (4-6 Hz), low alpha (6-9 Hz), high alpha (9-12 Hz) and beta (12-18 Hz). Like microstates, which are computed from amplitude-normalized data and scale-free maps, relative power is independent of overall amplitude, which also changes with head and skull growth. Individual peak frequency (IPF) was identified between 4 and 12 Hz after removal of the linear trend of the log-log spectrum, with the spectral center of gravity, a reliable index of the developing dominant rhythm in infancy (Elhamiasl et al., 2024), as an alternative estimate; peak height quantified the prominence of the dominant rhythm relative to its surroundings. As pre-specified, IPF was analyzed only for recordings with a clear peak (at least 0.05 $\log_{10}$ units above the surroundings and not at the 4- or 12-Hz boundary). Aperiodic and periodic components were not separated: over a usable range of less than one decade, with the infant peak spanning one-third to one-half of it, the aperiodic exponent would be unreliable, and the infant spectral trough between 10 and 20 Hz (Wilkinson et al., 2024) would bias it in an age-specific way. Band definitions followed the infant literature (Marshall et al., 2002). Reliability was assessed as split-half agreement (odd vs even windows, Spearman-Brown corrected; Brown, 1910; Spearman, 1910), agreement between social and nonsocial recordings within a session and stability across visits. Condition differences in relative band power were tested within children with Wilcoxon signed-rank tests (Holm-corrected across 15 tests; Holm, 1979).

#### S9. Spectral attenuation and coupling

Two extensions of the primary models (42 models; identical settings) incorporated five whole-scalp spectral measures defined for every recording: dominant frequency (center of gravity, 4-12 Hz), peak height, and relative power in the slow (2-4 Hz), theta (4-6 Hz) and alpha (6-12 Hz) bands.

Attenuation: The five measures (z-scored across recordings) were added as covariates to each primary model, so that age, condition and sex effects were estimated at equal spectral composition. The proportion of an effect explained by the spectrum was computed as 1 - (adjusted effect / primary effect), using posterior medians.

Coupling: To test whether children’s microstates track their spectra, the five measures were standardized within visit × condition, removing age and condition effects, and each was decomposed into the child’s mean (a between-child component: the child’s standing relative to age peers) and the recording’s deviation from that mean (a within-child component: a change in that standing). All ten terms were entered simultaneously in one model per map and measure, so that each coefficient reflects a unique contribution, expressed in outcome SD per predictor SD. Because alpha proportion correlated at 0.67-0.82 with dominant frequency, peak height and (negatively) slow proportion, the attribution among these measures is less certain than their joint contribution.

#### S10. Spectrum-preserving surrogates

To test whether the microstate findings follow from each recording’s spectral structure, we generated data that preserve this structure and destroy all other structure. Each continuous run of preprocessed EEG was subjected to multivariate phase randomization (Prichard & Theiler, 1994; Theiler et al., 1992), in which every frequency component receives the same random phase shift across channels. This procedure exactly preserves each channel’s power spectrum and all cross-spectra (verified numerically), and thus which scalp topographies carry power at which frequencies, while destroying nonlinear structure, bursts, nonstationarity within a run and any temporal organization beyond that implied by the cross-spectra. One surrogate was generated per recording ($n = 6,366$), seeded by the recording identifier, and processed with the identical microstate pipeline (spatial filtering, normalization, continuous runs, seven-map template, smoothing, minimum segment duration, edge rejection and correlation threshold), using the same functions as for the real data.

Real and surrogate data were compared with respect to (1) the level of each measure by visit; (2) individual differences, as the Spearman correlation between each recording’s real and surrogate values; (3) age effects (differences between visit means) and condition effects (mean within-child social - nonsocial differences), with duration and occurrence analyzed on the log scale and expressed as percentage change, each estimated in real and surrogate data on the same 2,000 bootstrap resamples of children to obtain 95% CIs for the proportion of each effect reproduced and for the real - surrogate difference; (4) within-child change between visits; (5) the full distribution of segment durations (median, 90th and 99th percentiles and proportion of segments exceeding 200 ms); and (6) $7 \times 7$ transition probabilities between consecutive segments (bridging unlabeled gaps no longer than the minimum segment, 7 samples or 27.3 ms).

#### S11. Simulations of discrete switching

Each simulation was built on a real recording (20 per visit), retaining its channels, sampling rate and continuous runs, and combined two sources with 5% white sensor noise. The background was the phase-randomized real recording: a Gaussian process with the recording’s own cross-spectrum, corresponding exactly to the null hypothesis. The switching component was a semi-Markov sequence of the seven template maps, with gamma-distributed dwell times (shape 2; means of 60, 100 or 150 ms). At each transition, the next map was drawn independently of the current one (excluding repeats), with probabilities set so that occupancies matched the observed coverage at that visit; the sequence therefore had no transition structure. The semi-Markov process served only to generate unambiguously discrete states with realistic dwell times, and no transition parameters were estimated or interpreted. Within each state, the scalp field was the map multiplied by a single source time course (the recording’s phase-randomized first principal component), so that it carried the recording’s own rhythm. Transitions were either abrupt or cross-faded over 10 ms. The switching share $w$, the proportion of variance due to switching, ranged from 0 (false-positive control) to 1 ($w$ = 0, 0.02, 0.05, 0.075, 0.10, 0.15, 0.20, 0.25, 0.50,

0.75 and 1). Each simulated recording and its surrogate were processed with the identical backfitting procedure (4,680 simulations in total).

The primary measures were the differences between data and surrogate in GEV and in coverage-weighted mean $|r|$, both of which increase monotonically with switching. The same differences were computed for the real data relative to their surrogates. To determine which effects are diagnostic of discrete states, a separate set of paired simulations (10m backgrounds; 40 per group; $w \geq 0.25$) compared a baseline group with a group in which Infant-map occupancy was reduced by 40% and a group in which all dwell times were lengthened by 25%.

#### S12. Seconds-scale clustering

Windowed coverage: Each continuous run of real and surrogate labels was divided into non-overlapping windows of 1, 2 and 4 s, and windows in which at least half of the samples were labeled were retained. The coverage of each map was computed per window and centered on the run mean. For each recording and map, we computed the variance of windowed coverage and its lag-1 autocorrelation in real and surrogate data and averaged across maps, weighting by coverage. Clustering in excess of the stationary spectrum was quantified as the real-to-surrogate variance ratio. Medians by visit × condition are reported with 95% CIs from 2,000 bootstrap resamples of children.

Band power: To test whether the excess reflects fluctuations in the strength of rhythms, the real and surrogate EEG were regenerated exactly (surrogate labels re-backfit from five recordings matched the stored labels in 100% of samples). Log power in five bands (1-3, 3-6, 6-9, 9-13 and 13-20 Hz, summed over channels) was computed per window, coverage deviations were regressed on power deviations and the variance ratio was recomputed on the residuals.

Stability: To test whether the excess is a property of the child, we computed Spearman correlations of each child’s excess between social and nonsocial recordings and across visits. Because a single surrogate per recording introduces noise, two estimates were used to bracket the true value: the log variance ratio, which this noise attenuates, and the residual from regressing log real variance on log surrogate variance, which may retain some stable spectral variance.

#### S13. Child-level brain-age analysis

Ridge regression (Hoerl & Kennard, 1970), implemented in glmnet (Friedman et al., 2010), was used to predict log age from each recording’s microstate features (coverage and duration of the seven maps; 14 features), spectral features (the five whole-scalp measures used for spectral attenuation) or both (19 features). Models were trained on all visits and both conditions, and predictions were obtained out of fold (10 folds grouped by child, with nested grouped folds for penalty selection; 6,355 recordings from 1,875 children). The brain-age gap was defined as predicted minus actual log age and corrected for regression to the mean within visit × condition by residualizing on actual age; a child’s gap at a visit was the mean across the two conditions. Accuracy was the Pearson correlation between predicted and actual log age across all recordings and the Spearman correlation within visits.

The microstate gap was residualized at three levels of stringency: on the spectral gap; additionally on the five spectral measures; and additionally on 20 regional spectral measures (the five measures in frontal, central, temporal and posterior regions).

Stability was quantified as the Spearman correlation of each gap between a child’s social and nonsocial recordings and across visits, with 95% CIs from 2,000 bootstrap resamples of children.

#### S14. Map distinctness and quality checks

Because k-means returns k maps whether or not the data form k clusters, we tested whether each template map corresponded to a distinct cluster of individual maps. From the individual-recording maps at $k = 7$, 60,000 were sampled (10,000 per visit × condition), average-referenced, normalized to unit length and aligned in polarity, and each was labeled by its best-matching template map. In the full 32-channel space, we computed the silhouette (Rousseeuw, 1987; cosine distance; random subsample of 9,000 maps), the purity of each map’s 30 nearest neighbors (the proportion sharing its label) and a blend gap, defined as a map’s correlation with its own template map minus its fit by the best weighted combination of the two most similar other template maps. A blend gap near zero indicates that a map is reproduced by a mixture of two others. Uniform manifold approximation and projection (UMAP; McInnes et al., 2018; 30 neighbors, minimum distance 0.1, cosine metric) was used for visualization only.

To test whether pooling conditions was justified, templates were computed separately for social and nonsocial recordings at each visit (k = 4-7) and matched between conditions. At 3 years, where agreement was lowest, a null distribution was obtained by randomly assigning each child’s two recordings to two pseudo-groups, one recording in each, and fitting both groups as for the condition templates (25 permutations × k = 4-7; 200 fits). The weakest matched pair in the real comparison was compared with this null.

For the Infant map and M7, Spearman correlations of coverage with each preprocessing index and quality control metric were computed within each visit × condition cell. Coverage was regressed on the interpolation of each frequently interpolated channel (ordinary least squares, adjusting for visit, condition and the other channels; FDR correction across channels and maps), and any association was compared with the map’s loading on that channel. Agreement of coverage between conditions within a session was compared with agreement across visits. Because S1 and S5 coverage was associated with preprocessing indices, we further tested whether a single channel accounted for the association (the noisiest channel in each recording, channel dominance of the residual after removing the map and refits omitting one channel at a time) and whether it reflected outliers or a gradient across recordings.

To determine whether samples below the correlation threshold reflected artifacts, we compared their proportion in real and surrogate data, located them within each recording’s GFP distribution, correlated their proportion with quality control metrics within visit × condition and refit the age models with unlabeled time as an additional category.

To test whether the Infant map acts as a hub or transition state, label sequences were analyzed within each continuous run. Unlabeled gaps no longer than the minimum segment (7 samples, 27.3 ms) between two labeled segments were bridged, and longer gaps ended the sequence. For each recording and map, we computed (1) the GFP position of the map, as its median within-recording GFP percentile and as the share of GFP peaks falling on the map divided by its coverage (peak ratio; values above 1 indicate that the map occurs preferentially at peaks); (2) pass-through, the proportion of the map’s segments that connected two different maps ($a \rightarrow k \rightarrow b$, $a \neq b$) rather than returning to the preceding map, relative to the proportion expected from 100 constrained shuffles of the recording’s segments (order randomized, no identical neighbors); and

(3) routing share, the share of all connecting segments carried by each map, observed vs expected. All measures were corrected for how common each map was.

#### S15. Spectral context and spatial projections of the maps

To test whether maps occur in distinct spectral states, time-resolved power was estimated with Morlet wavelets (2-18 Hz in 1-Hz steps, three cycles, averaged over channels) on the continuous runs used for backfitting, so that every sample was aligned with its map label; samples within 0.75 s of a run edge were discarded. Because microstate segments are shorter than the wavelets (0.17-1.5 s), this analysis measures the spectral context in which a map occurs rather than the spectrum within a segment. For each map, power during its samples was compared with GFP-matched samples of the other maps from the same recording (primary comparison), because maps differ in field strength, and with the recording as a whole. Comparisons were expressed as $\log_{10}$ ratios of band shares (slow, theta, alpha 6-12 Hz, beta and each child’s dominant band, center of gravity ± 2 Hz) and of overall power. Medians across children are reported by visit with bootstrap 95% CIs; a difference of at least 5% (0.02 $\log_{10}$ units) was considered meaningful. The prespecified test was a lower dominant-band share during Infant-map samples than during GFP-matched samples.

Each recording’s 32 × 32 cross-spectral matrix (multitaper, 2-s windows, 2-18 Hz) was estimated once, from which the spectrum of any spatial projection follows exactly. We computed (1) the proportion of power in each band removed by projecting out the subspace spanned by the seven maps, compared with the recording’s top seven principal components (the maximum removable by any seven-dimensional subspace) and with 50 random seven-dimensional subspaces; (2) the power carried by each map’s direction, compared with 200 random directions; and (3) the spectrum of each map’s time course, obtained by least-squares unmixing, with its band shares, dominant frequency (center of gravity, 4-12 Hz) and peak height. Subspace removal was repeated on the spectrum-preserving surrogates.

#### S16. Cross-spectral eigenmodes and surrogate brain-age gaps

Each recording’s 32 × 32 real cross-spectral matrix was estimated from the same 120 1-s epochs, spatial filter and average reference used for backfitting (Hann window, 1-Hz bins). Matrices were summed within the five bands of S8 (2-4, 4-6, 6-9, 9-12 and 12-18 Hz) and divided by their trace. Eigenmodes were the top seven eigenvectors of the average normalized matrix in each band. Neither the maps nor age were used to obtain them. For Supplementary Fig. S4, eigenmodes were computed from all recordings and compared with each map by the absolute spatial correlation and by the share of the map’s variance lying within the top three eigenmodes.

For brain-age prediction, eigenmodes were recomputed within each training fold, and each recording was described by the log share of its power along each eigenmode (35 features). Ridge models predicted log age from eigenmode, microstate and spectral features and their combinations (scikit-learn RidgeCV; 10 child-grouped folds from scikit-learn GroupKFold, with 5 inner folds for penalty selection; 6,265 recordings from 1,868 children). Gaps were bias-corrected within visit × condition as in S13. The microstate gap residualized on the 20 regional measures (S13) was further residualized on the eigenmode gap and the 35 eigenmode features. To avoid overfitting, residuals were cross-fitted: the residualizing regression was fitted per visit × condition on the training children of each fold and applied to the held-out children. Gains in mean within-visit accuracy were bootstrapped over children (500 resamples). Accuracy was computed as in S13, except that within-visit correlations were Pearson.

For the surrogate test, the microstate model trained on real data in each fold was applied to the microstate features of each held-out recording’s spectrum-preserving surrogate (S10), giving a surrogate gap. The real microstate gap was residualized on the surrogate gap and the 14 surrogate microstate features (cross-fitted as above). As a benchmark, the real and surrogate gaps were each residualized on the spectral gap, the 25 whole-scalp and regional measures, the eigenmode gap and the eigenmode features, and the stability of the two remainders was compared. These analyses used the 6,265 recordings from 1,868 children with all regional measures. Stability was estimated as in S13.

### Supplementary Results

#### R1. Sample and quality control

The flow of child-visits from preprocessing to the analyzed sample is shown in Supplementary Fig. S1. Most exclusions reflected first-stage quality control (371, 329 and 84 child-visits at 5 months, 10 months and 3 years) and the age windows (83, 146 and 14). The second, multivariate quality-control step removed 14 sessions at 5 months, 6 at 10 months and 8 at 3 years. Of the 1,875 children, 922 (49.2%) were girls (637 of 1,293 at 5 months, 507 of 1,070 at 10 months and 416 of 820 at 3 years). Maternal education was the highest level of schooling the mother had attended in the Netherlands (or, if educated only abroad, the highest level obtained), reported during pregnancy, updated at 10 months and 3 years when the mother reported a change, and was grouped as low (primary or pre-vocational secondary), middle (senior general secondary, pre-university or secondary vocational) or high (higher professional or university). Household income was the gross monthly income of the household (or of the mother, if single) reported at each visit. When the monthly amount could not be estimated, it was derived from the reported annual income band, and when it was missing at a visit, the most recent earlier report was used. At 5 months, 10 months and 3 years, maternal education was low for 3.6%, 2.5% and 2.9% of children, middle for 10.7%, 10.6% and 11.0% and high for 85.7%, 87.0% and 86.1% (missing for 60, 50 and 37 children). Household income was below €2,000 for 2.4%, 3.4% and 4.7%, €2,000-3,000 for 7.2%, 7.4% and 5.7%, €3,000-4,000 for 17.5%, 16.5% and 19.8% and above €4,000 for 72.8%, 72.7% and 69.8% (missing for 100, 66 and 49).

**Supplementary Table S1.** Replicability of the number of maps and presence of each map by age.

| Age | Replicable k (% of splits) | Maps present (first k) | Not present |
| --- | --- | --- | --- |
| 5m | 5 (92), 6 (100) | S1-S5 (5); Infant (6) | M7 (best, 62%) |
| 10m | 4 (100), 5 (100) | S2, S3, S5 (4); S1, S4 (5) | Infant (100% at k = 7, not replicable); M7 (best, 58%) |
| 3y | 7 (96) | S1-S3, S5, M7 (7) | S4 (best, 66%); Infant (0%) |

#### R2. Map identities and condition-specific templates

Compared with the seven adult maps (Custo et al., 2017), S3 corresponded to map A ($r = 0.99$), S5 to C (0.98), M7 to G (0.96), S1 to F (0.95) and S2 to B (0.95). S1 also resembled canonical map C ($r = 0.90$). S4 resembled D only moderately ($r = 0.71$; next best, G, 0.68), and the Infant map matched no adult map ($r \leq 0.23$). At 5 and 10 months, S1-S5 matched across ages at $k = 5$ with $|r| \geq 0.98$. The Infant map overlapped with every other map by $|r| \leq 0.25$. In template-free analyses of individual-recording maps, silhouettes ranged from 0.18 (Infant map) to 0.63 (M7) and nearest-neighbor purity from 0.81 to 0.99. The Infant map and S4 were the least blend-like maps (blend gap 0.24 and 0.22; remaining shared maps, 0.10-0.14). M7 was the most compact cluster but was largely reproduced by a mixture of S2 and S4 (blend gap 0.05).

Templates computed separately for social and nonsocial viewing matched at every replicable k ($|r| \geq 0.96$). Mismatches occurred only at non-replicable k, where the two conditions filled the last position with different maps. At 10 months and $k = 6$, the social template included M7 and the nonsocial template the Infant map ($|r| = 0.33$), consistent with less Infant-map time during social viewing. At 3 years and $k = 5$, the weakest matched pair ($|r| = 0.57$) differed more than expected from random reassignment of condition labels (null median, 0.78; permutation $p = .038$), whereas at $k = 4$, 6 and 7 it did not ($p = .96$-1.00).

#### R3. Template fit

About 7% of samples were unlabeled (median 7.2-7.9% by visit × condition). These samples occurred at moments of low field strength (median GFP percentile 15-17 within recordings) and were as frequent in surrogates (surrogate/real ratio 1.02). Within visit, their share correlated with the metrics of topographic instability (GFP-GMD correlation, $\rho = 0.26$-0.50; GMD at GFP peaks, 0.16-0.41; GFP peak rate, 0.21-0.36) but only weakly with the amplitude-based artifact metrics ($|\rho| \leq 0.31$), and age changes in every measure were the same in the cleaner and noisier halves of recordings ($r = 0.99$).

With the five shared maps only, 12-14% of samples were unlabeled (median 12.8%), and S1-S5 coverage, mean duration and occurrence correlated with the seven-map values at $\rho = 0.95$-0.99.

#### R4. Robustness of developmental effects

Within- versus between-child effects. Of 63 between-minus-within contrasts, 47 had credible intervals including zero. The remainder involved mainly S3 and S4 over intervals starting at 5 months (11 of 16), small differences in S1, S5 and Infant-map duration between 5 and 10 months, and Infant-map occurrence, whose decline from 10 months to 3 years was larger within than between children (-25% vs -22%); for Infant-map coverage the corresponding difference was not credible (-2.69 vs -2.46 pp).

**Supplementary Table S2.** Key age-related changes from 10m to 3y in the primary model, in children with all three visits and within children (Mundlak model).

| Change, 10m → 3y | Primary | All three visits (n = 265) | Within-child |
| --- | --- | --- | --- |
| Infant-map coverage (pp) | -2.60 | -2.72 | -2.69 |
| S2 coverage (pp) | +1.81 | +1.92 | +1.82 |
| S3 coverage (pp) | +2.49 | +2.54 | +2.53 |
| M7 coverage (pp) | +0.86 | +0.84 | +0.89 |
| Infant-map occurrence (%) | -23.9 | -24.8 | -25.0 |

Children who did and did not return differed on their earlier-visit measures by $|d| \leq 0.19$. Five of 87 tests survived FDR correction (three microstate measures from 5 to 10 months and two quality measures from 5 months to 3 years), and return was predicted slightly above chance from 5 months to 10 months and to 3 years (AUC 0.54 and 0.55, permutation $p = .02$) but not from 10 months to 3 years (AUC 0.52). Returning children had slightly less S3 coverage and occurrence ($d = -0.16$ and $-0.18$) and longer S4 durations ($d = 0.17$) at 5 months, and slightly cleaner earlier recordings ($d = -0.16$ to $-0.17$). Each difference runs in the direction that would attenuate rather than produce the corresponding age effect, and the age effects were unchanged within children (Supplementary Table S2).

No sex effect on coverage exceeded 0.7 pp (largest, S4: +0.6 pp in boys at 5m and 10m).

Adjustment for quality indices removed the 5m to 10m increase in S1 coverage and the 10m to 3y increase in S4 occurrence, which tracked a quality gradient; these changes are therefore not interpreted. The association was a gradient across recordings ($|\rho| = 0.46$ with the ratio of the noisiest to the median channel amplitude and 0.12-0.20 with variance retained after ICA and number of components removed) rather than an effect of outliers, and no single channel accounted for it. With the five-map template, condition effects on S2 coverage and occurrence at 5 months disappeared, indicating that they are a by-product of the Infant-map effect.

#### R5. Spectrum

At 5 months, a clear peak was present over central sites in 82% of recordings, more often than in the whole-scalp spectrum (54-59%), consistent with an early central rhythm. The additional theta during social viewing came at the expense of alpha and beta at 10 months and of slow activity at 3 years. Split-half reliability of the spectral measures was $\geq 0.94$, and stability between adjacent visits was 0.23-0.56. Spectral measures agreed closely between conditions within a visit ($\rho$ = 0.73-0.97) but were only weakly stable from 5 months to 3 years ($\rho$ = 0.03-0.36).

#### R6. Spectral coupling

Between children (within age and condition), higher slow power was associated with longer durations of every map (+0.27 to +0.44 SD per SD), whereas theta power was only weakly and inconsistently related to duration (-0.11 to +0.08 SD). Within children, higher alpha power was associated with greater coverage of S3 and M7 (+0.10 and +0.28 SD) and lower coverage of S1, S5 and the Infant map (-0.16 to -0.21 SD). Dominant frequency added little beyond band power.

Compared with GFP-matched samples of the other maps, no map differed by more than 3% in any band or in overall power at any visit (largest $|\log_{10} \text{ratio}|$, 0.010). During Infant-map samples, the dominant-band share was 0.6-0.7% (5 and 10 months) to 2.1% (3 years) lower than during matched samples. Compared with the recording as a whole, Infant-map and M7 samples had 2-5% lower overall power, and unlabeled samples had a 7-10% higher beta share and 5-7% lower power.

#### R7. Spectrum-preserving surrogates

Global fit: Explained variance was identical in real and surrogate data (GEV 0.63-0.64). Surrogates had 1.1-1.8% more unlabeled samples and durations 0.1-1.0% shorter.

Individual differences: Across recordings, real and surrogate values correlated at $\rho$ = 0.78-0.93 for occurrence and $\rho$ = 0.54-0.91 for duration.

Coverage: Surrogates matched the coverage of every map at every visit (surrogate/real, 0.99-1.02) and reproduced 98% of the S2 increase, 98% of the S3 increase, 95% of the S5 decrease and 101% of the Infant-map decline from 10 months to 3 years.

Effects: Of 39 age effects, 14 differed credibly between real and surrogate data, and of 52 condition effects, 12 did; differences were small in absolute terms. The largest relative discrepancies were S5 condition effects (10-73% reproduced in infancy and 195% for occurrence at 3 years) and S3 condition effects (111-140%).

Dwell-time distributions: Real and surrogate duration percentiles differed by 0.0-2.0 ms at the 90th percentile and 1.0-5.9 ms at the 99th percentile; the share of segments longer than 200 ms differed by at most 0.2 percentage points; and the 99th percentile itself was 118-275 ms.

Transitions: Transition probabilities differed by at most 0.007. Because the simulated switching sequences had no transition preferences (Supplementary Methods S11), the sensitivity of this comparison was not established, and it is reported descriptively. In real data, the Infant map was traversed between two other maps no more often than chance, and its share of transitions matched its frequency.

Spatial subspace: Projecting out the seven-map subspace removed 73-75% of signal power, 90-93% of the maximum achievable by the same number of principal components, identically in real and surrogate data. Projecting the maps out of adult resting EEG gave a similar result (91% of variance, against 95% for seven principal components; Zanesco & Perez, 2026). Removal was similar across 2-12 Hz (65-79%) and lower in beta (58%), and the maps removed no more dominant-band power than the principal components did (difference, 0.2-0.7 percentage points). The time course of every map carried the same dominant rhythm, whose frequency rose with age (5.3-5.9 Hz at 5 months, 5.8-6.7 Hz at 10 months and 7.6-8.3 Hz at 3 years).

#### R8. Simulations

GEV increased with switching weight w by +0.003 at $w = 0.10$, +0.017 at $w = 0.25$, +0.056 at $w = 0.50$ and +0.19 at $w = 1$.

#### R9. Seconds-scale clustering

Windowed coverage varied more in real than surrogate data in 54-65% of recordings. Lag-1 autocorrelation of windowed coverage was higher by 0.00 to +0.02, while mean coverage differed by at most 0.002. At 2-s windows, the variance ratio in infancy was largest for S1, S3 and S5 (1.05-1.08) and smallest for the Infant map at 5 months (1.01). The clustering ratio was not stable within children across visits ($\rho = -0.09$ to 0.05), and the residual after spectral adjustment only weakly so ($\rho = 0.00$ to 0.07). Windowed band power was 1.1-2.1 times more variable in real than surrogate data, yet explained no more of windowed coverage (median $R^2$ at 2-s windows, 0.12-0.13 in both).

#### R10. Child-level profile

Microstate coverage agreed between conditions within a session at $\rho$ = 0.63-0.87 and duration at $\rho$ = 0.45-0.81. When regional spectral measures were included in the residualization, they accounted for about 53% of the microstate brain-age gap.

**Eigenmodes.** The top seven eigenmodes carried 80-94% of power in each band. Each map’s best single eigenmode was S1, mode 1 (theta, $|r| = 0.96$); S2, mode 2 (high alpha, 0.81); S3, mode 2 (low alpha, 0.80); S4, mode 3 (low alpha, 0.98); S5, mode 1 (high alpha, 0.97); Infant, mode 4 (low alpha, 0.94); and M7, mode 2 (slow, 0.97). In its best band, 99.3-99.9% of each map except the Infant map lay within the top three eigenmodes (Infant, 84%).

**Brain-age prediction.** Predicted and actual age correlated at $r = 0.92$ for eigenmode features (mean absolute error, 1.9 months), 0.78 for microstate features (3.5 months), 0.85 for spectral features, and 0.93 for spectral and eigenmode features with or without microstate features. These models reproduced the accuracy of the main models for microstate and spectral features (0.78 and 0.84). Within visits (5m, 10m, 3y), $r$ was 0.31, 0.21 and 0.35 for eigenmode features and 0.16, 0.15 and 0.24 for microstate features. Eigenmode features improved mean within-visit accuracy over microstate features by 0.11 (95% CI 0.07 to 0.14) and over spectral features by 0.07 (0.05 to 0.09). Microstate features added 0.005 (0.001 to 0.010) to spectral and eigenmode features.

**Residual stability.** With eigenmode power added to the regional adjustment, 78% of the variance of the microstate gap was removed (cross-fitted; 79% in sample), and agreement of the remainder between conditions fell from 0.66 to 0.45. The real microstate model predicted age from surrogate features almost as well as from real features ($r = 0.78$ in both). Residualizing the real gap on its surrogate removed 87% of its variance. The remainder agreed between conditions at $\rho = 0.07$ (95% CI 0.05 to 0.10) and across visits at $\rho = 0.03$ (-0.05 to 0.11), 0.11 (0.01 to 0.20) and 0.04 (-0.05 to 0.14). When the real and surrogate gaps were both residualized on spectral, regional and eigenmode measures (80% removed in both), the remainders were similarly stable. They agreed between conditions at 0.35 in both, and across visits at 0.17, 0.15 and 0.07 (real) and 0.11, 0.09 and 0.11 (surrogate).

**Supplementary Table S3.** Stability of the brain-age gap across visits (Spearman $\rho$). Rows beginning with + add an adjustment to the row above. The last three rows are from Supplementary Methods S16.

| Gap | 5m-10m | 10m-3y | 5m-3y |
| --- | --- | --- | --- |
| Spectral | 0.58 | 0.58 | 0.35 |
| Microstate | 0.42 | 0.48 | 0.25 |
| Microstate, adjusted for the spectral gap | 0.24 | 0.38 | 0.08 |
| + five spectral measures | 0.23 | 0.35 | 0.12 |
| + 20 regional spectral measures | 0.22 | 0.33 | 0.09 |
| + eigenmode power | 0.20 | 0.20 | 0.08 |
| Surrogate microstate gap | 0.40 | 0.47 | 0.21 |
| Microstate, adjusted for its surrogate | 0.03 | 0.11 | 0.04 |

#### R11. Infant map and M7: quality and topography

Within age and condition, Infant-map coverage correlated with preprocessing indices at $|\rho| \leq 0.05$ and with quality control metrics at $|\rho| \leq 0.15$. Of 10 frequently interpolated channels, only interpolation of Fz was associated with coverage after FDR correction (+6.9%, $q = .017$), a channel with a loading of 0.14. The map’s main pole was occipital-midline (Oz 0.37, O2 0.32, O1 0.29), opposed by bilateral temporal and centro-temporal sites (T8 -0.32, T7 -0.28, CP6 -

0.28, CP5 -0.26), with weak frontal-midline loading. Coverage agreed between conditions within a session ($\rho = 0.84$) and across visits at $\rho = 0.28$-$0.31$. M7 coverage was not associated with quality indices and rose only with interpolation of Pz (+6.7%, $q = .017$; loading 0.11), but M7 was the least reliable map between conditions within a session ($\rho = 0.72$, compared with 0.78-0.86 for the other maps).

### Supplementary Figures

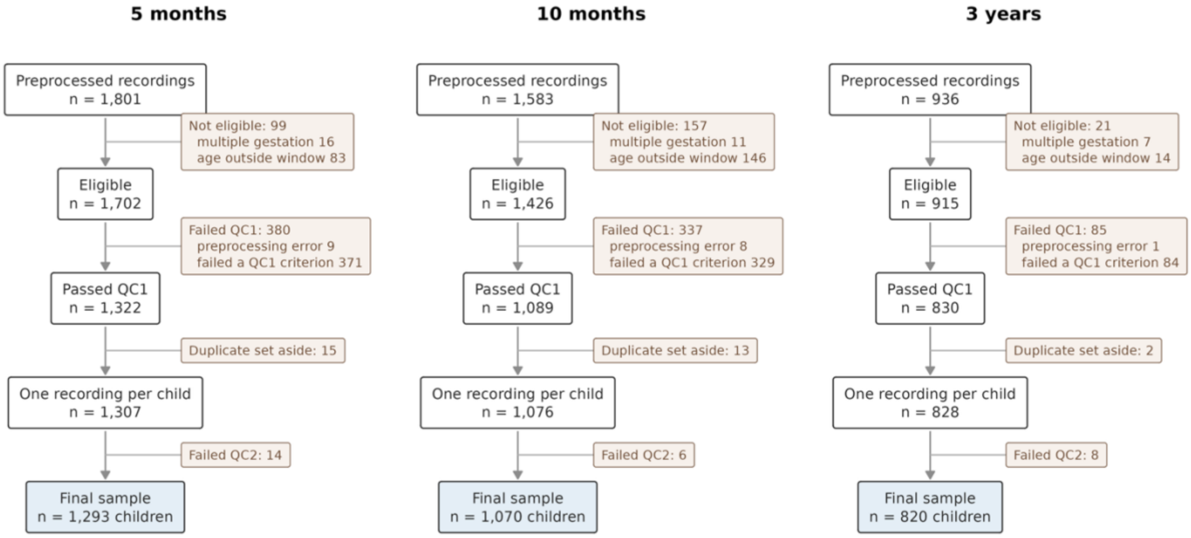



**Supplementary Fig. S1. Sample flow.** Child-visits retained and excluded at each step, by visit.

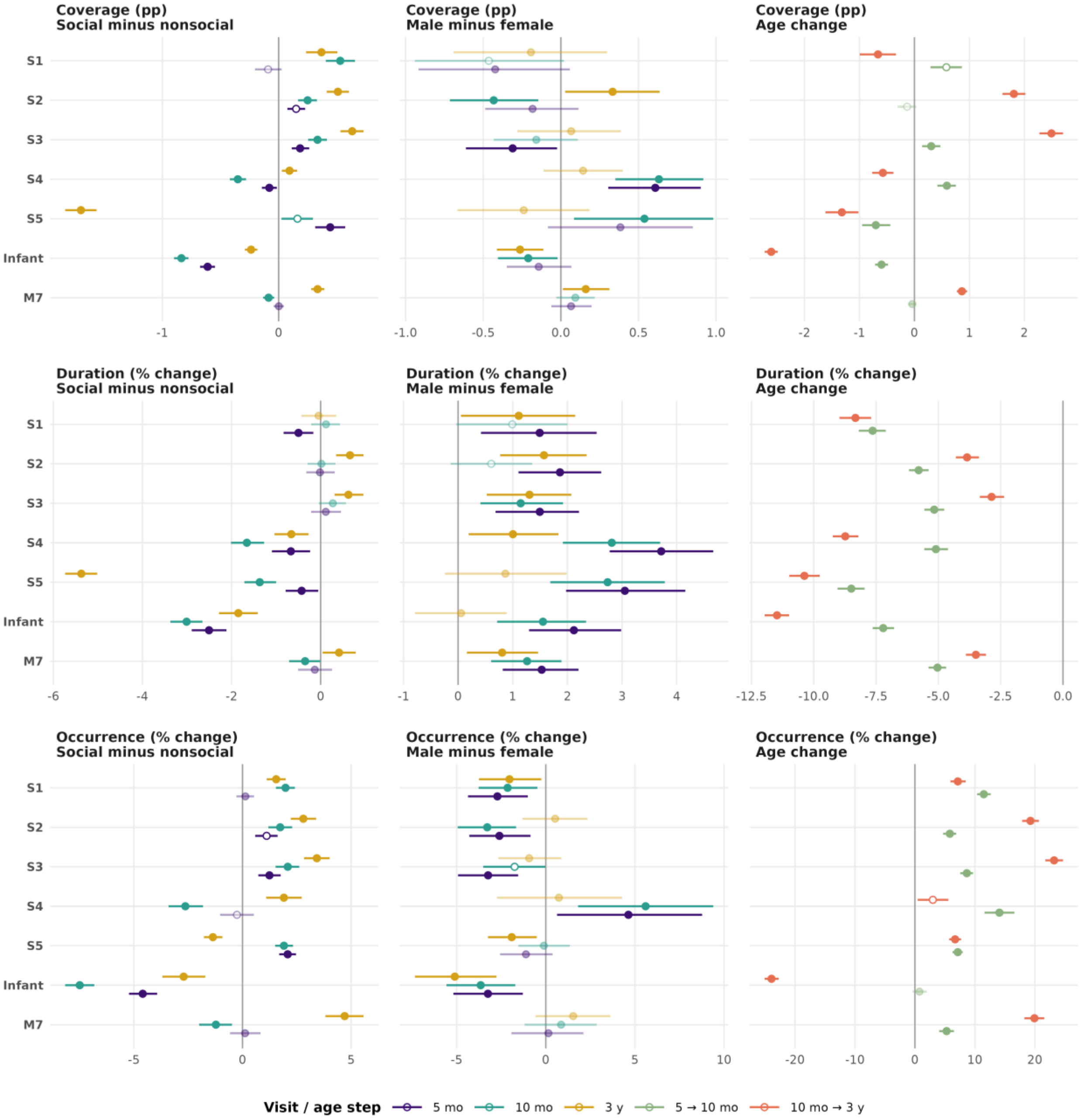


**Supplementary Fig. S2.** Condition, sex and age effects for every map and measure. Posterior median and 95% CrI. Faded, CrI includes zero; open, not robust to quality covariates or the five-map template.

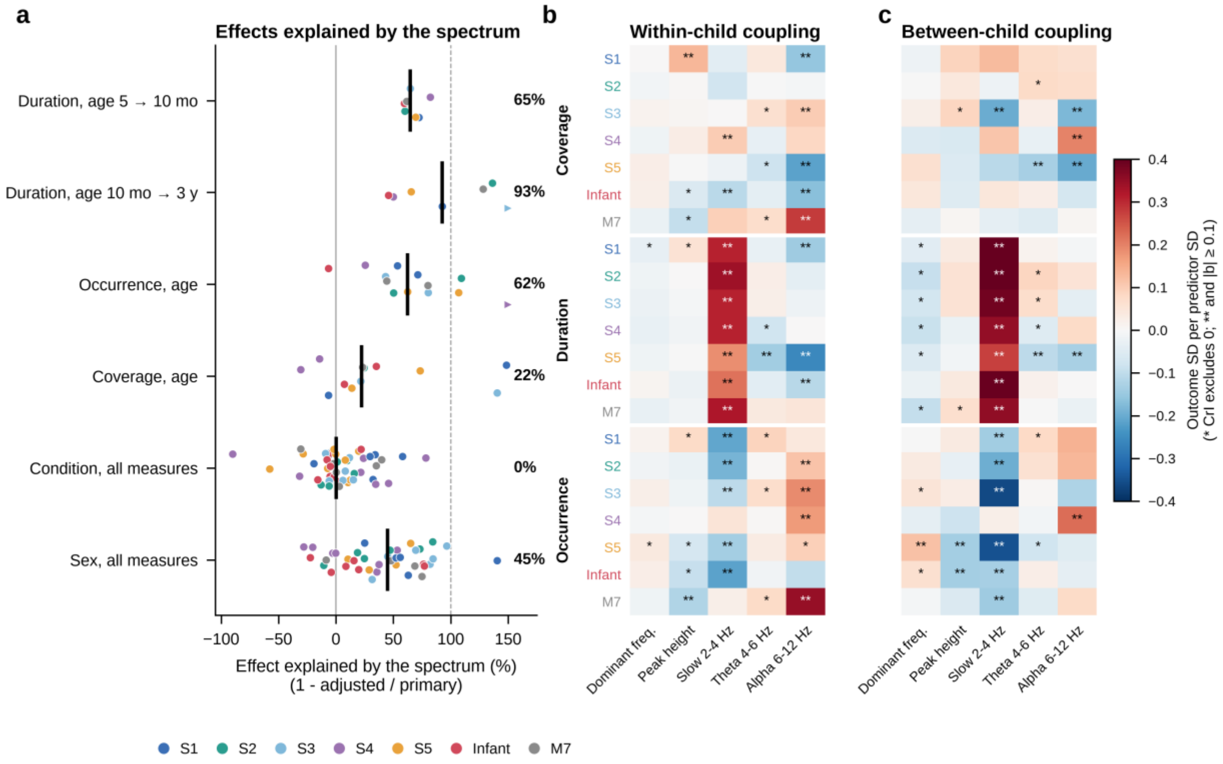


**Supplementary Fig. S3.** Spectral contributions to microstate development. (a) Proportion of each effect explained by the spectrum; points are maps, vertical lines are medians, and arrowheads mark values beyond the axis limits. (b, c) Within- and between-child coupling of spectral measures with coverage, duration and occurrence.

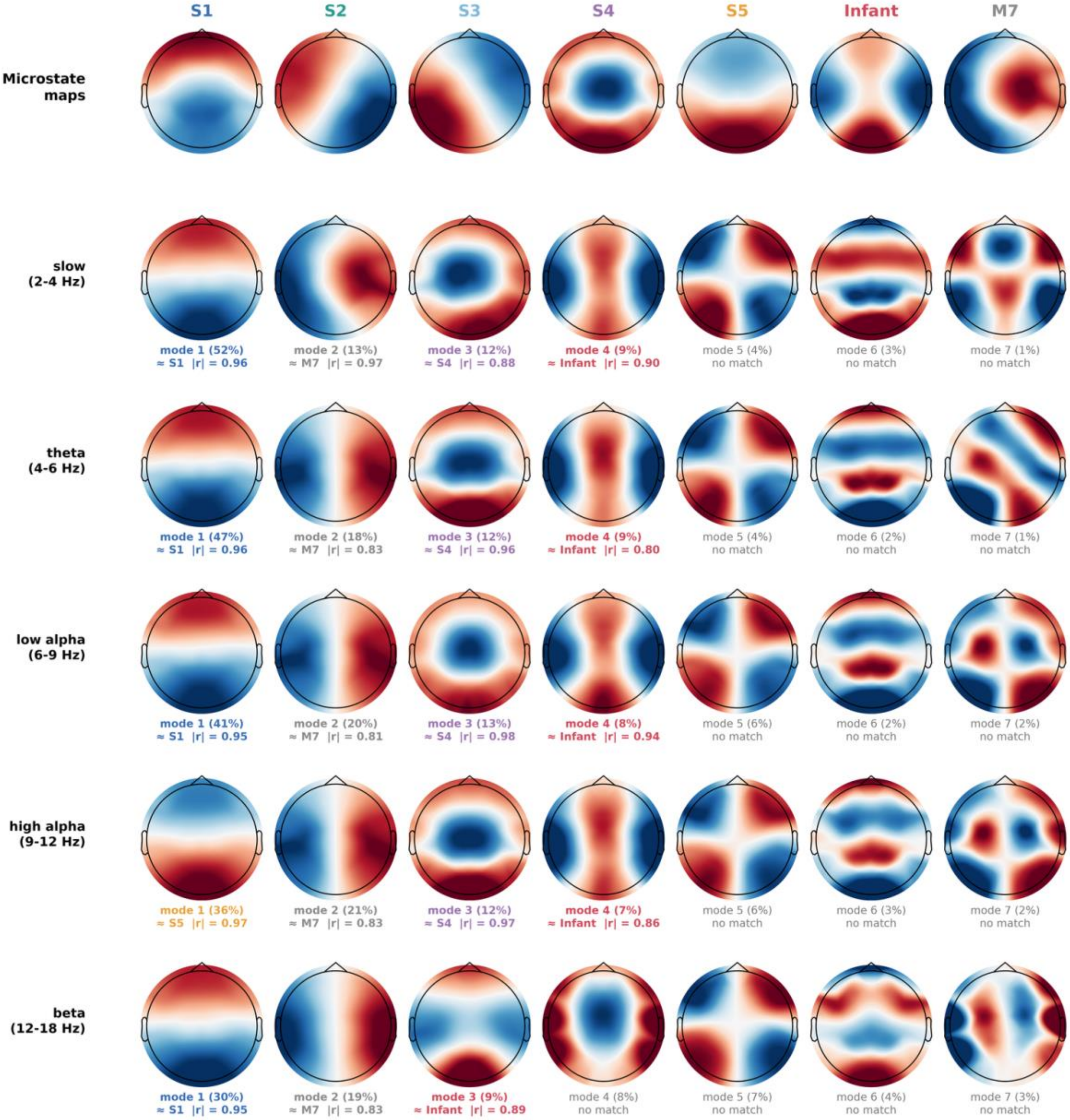


**Supplementary Fig. S4.** Microstate maps and the leading eigenmodes of the cross-spectrum. Top row, the seven microstate maps. Other rows, the top seven eigenmodes of the average power-normalized cross-spectrum in each band, computed from all recordings without reference to the maps. Columns in these rows are ordered by eigenmode, not by map. Below each eigenmode are its share of power in that band and, where $|r| \geq 0.80$, its best-matching map. Polarity is arbitrary.
